# Nanobodies reveal distinct inhibitory sites on the enterovirus 2C ATPase

**DOI:** 10.64898/2026.12.13.773635

**Authors:** Meryl Haas, Cynthia E. Kelley, Víctor Pisabarro Montoro, Tim Donselaar, Sarah Attoumani-Madi, Marianthi Chatziandreou, Ieva Drulyte, Frank J.M. van Kuppeveld, Bruno Coutard, Joost Snijder, Daniel L. Hurdiss

## Abstract

Enteroviruses are important human pathogens for which antiviral treatment options remain limited. The conserved viral 2C ATPase is an attractive antiviral target, yet the range of sites through which its activity can be inhibited remains incompletely understood. This is partly due to challenges associated with the biochemical and structural characterization of 2C. Here, we employed soluble, enzymatically active 2C oligomers from Coxsackievirus B3 (CV-B3) and 2C proteins from three other picornaviruses to probe inhibitory regions using nanobodies. We generated five nanobodies targeting CV-B3 2C, of which three inhibited ATP hydrolysis. Hydrogen–deuterium exchange mass spectrometry (HDX-MS) localized the binding region of inhibitory VHH24 to the zinc finger motif and revealed distal conformational changes near a previously identified pocket binding an allosteric inhibitor. In contrast, inhibitory VHH18 recognized the tip of the C-terminal helix of 2C, a region implicated in oligomerization. This epitope was further characterized by C-terminal truncation, AlphaFold 3 modelling, and cryo-electron microscopy. VHH18 also inhibited the ATPase activity of enterovirus A71 and poliovirus 2C, indicating conservation of this inhibitory region across enteroviruses. Together, these findings establish inhibitory nanobodies as molecular probes for investigating 2C function and identify distinct functionally vulnerable regions of 2C for future antiviral drug discovery.

## INTRODUCTION

Enteroviruses (EVs) are non-enveloped, positive-sense RNA viruses belonging to the genus *Enterovirus* within the family *Picornaviridae*. They include important human pathogens, such as enterovirus A71 (EV-A71), coxsackievirus B3 (CV-B3), and poliovirus, and cause a broad spectrum of diseases ranging from mild, self-limiting illness to severe manifestations, including meningitis, encephalitis, myocarditis, and poliomyelitis.^1,2^ While effective vaccines have been developed for poliovirus and EV-A71, the considerable antigenic diversity among enteroviruses complicates the development of broadly protective vaccines.^2^ No direct-acting antiviral treatments have been approved, highlighting the need for antiviral strategies targeting conserved viral functions.^1,3^

The enteroviral nonstructural protein 2C is a conserved component of the viral replication machinery, making it an attractive antiviral target.^4,5^ 2C belongs to helicase superfamily 3 (SF3) and contains a C-terminal, AAA+ ATPase domain harboring Walker A and B motifs, motif C, and an arginine finger that contributes to an intersubunit catalytic site.^4,6^ The ATPase domain is also associated with a zinc finger motif and a C-terminal helix that is proposed to support oligomerization, whereas an N-terminal amphipathic region of 2C mediates membrane association and oligomerization.^4,6,7^ ATPase activity is closely linked to oligomerization, suggesting that coordinated interactions between adjacent protomers are important for 2C function.^8,9^ However, unfavorable biochemical properties of 2C have complicated structural characterization of full-length 2C. Indeed, 2C is only weakly soluble, mainly due to its amphipathic N-terminal region, which renders the protein refractory to production and purification in a homogeneous form. This has prompted the development of soluble constructs.^4,9^ Biochemical studies of recombinant 2C have reported a range of RNA-associated activities, including RNA binding, helicase activity, and RNA chaperoning.^10,11^ More recently, reconstitution of full-length poliovirus 2C on membranes demonstrated ATPase activity, membrane clustering, and RNA recruitment, with a preference for double-stranded RNA.^7^ This study, and others, also identified ribonuclease activity but did not detect helicase activity. Recent structural advances have provided a new perspective on the potential function of these viral ATPases. In our recent study of the homologous norovirus NS3 protein, we resolved an asymmetric split lock-washer hexamer and proposed a model in which NS3 functions as a membrane-spanning RNA translocase, potentially coupling ATP hydrolysis to RNA transport across replication organelle membranes.^12^ We further extended this model to CV-B3 2C using AlphaFold 3 predictions incorporating RNA and lipid components, which suggested a similar continuous RNA conduit through the membrane-associated hexamer. Complementing these findings, a recent preprint reported a cryo-EM structure of FMDV 2C assembled as a hexamer with single-stranded RNA bound within its central pore.^13^ Together, these studies support the possibility that related viral SF3 ATPases function as RNA-translocating motors, although their proposed role in transporting RNA across membranes remains to be demonstrated directly.

Several studies have shown that enterovirus 2C can be targeted by small-molecule antivirals and inhibitory peptides.^5,14,15,16,17^ Structural analysis of EV-A71 2C revealed that the C-terminal helix of one 2C protomer engages a complementary pocket on a neighboring protomer, contributing to oligomerization, ATPase activity, and viral replication.^4^ Peptides derived from this C-terminal region were subsequently shown to compete for the corresponding pocket, hindering 2C oligomerization, impairing RNA helicase activity, and inhibiting enterovirus replication.^5^ Another structural study on CV-B3 2C identified an allosteric binding pocket targeted by the antiviral compound fluoxetine.^9^ More recently, inhibitor-guided genetic analysis has provided further evidence for functionally distinct regions within enterovirus 2C, highlighting the susceptibility of 2C to inhibition through different protein surfaces.^18^ Nevertheless, which additional regions of 2C are susceptible to inhibition, and how their engagement affects enzymatic activity and conformational dynamics, remain important questions. Nanobodies have emerged as molecular probes for investigating protein interactions and structural states due to their small size, high specificity, and ability to recognize conformational epitopes.^19^ Also known as VHHs, nanobodies comprise the antigen-binding variable domains of camelid heavy-chain-only antibodies.^20^ Importantly, screening nanobodies for both binding and functional inhibition enables the identification of binders that interfere with protein activity, while non-inhibitory binders provide useful comparators. The potential of this approach was demonstrated by Keown et al.^21^, who used nanobodies to identify and structurally characterize multiple inhibitory sites on the influenza A virus RNA polymerase. Furthermore, nanobodies can be combined with hydrogen-deuterium exchange mass spectrometry (HDX-MS) and structural methods to investigate binding interfaces and conformational effects.^22^ Such an approach may be particularly valuable for 2C, where oligomerization and coordinated conformational changes are likely central to its proposed motor function.^9,12^

In this study, we combine biochemical, computational, and structural approaches to identify inhibitory sites on CV-B3 2C using nanobodies. We establish soluble, enzymatically active 2C constructs and characterize a panel of nanobodies that bind the ATPase domain but differ in their ability to inhibit ATP hydrolysis. We subsequently use HDX-MS to localize the binding regions of two inhibitory nanobodies and investigate associated conformational changes. AlphaFold 3 modelling and cryogenic electron microscopy (cryo-EM) provide additional structural insight into recognition of the C-terminal helix of 2C, while biochemical assays assess conservation of this inhibitory epitope across enterovirus 2C proteins.

## RESULTS

### Engineering soluble and enzymatically active 2C hexamers

Previously, we reported a soluble minimal construct of the Coxsackievirus B3 (CV-B3) 2C protein comprising the AAA+ ATPase domain, in which deletion of the first 115 amino acids was combined with an N-terminal hexamerization domain to restore enzymatic activity (hex-2C ΔN115; Figure 1A).^9^ To enable biochemical characterization of a construct that retains more of the native 2C architecture, we sought to extend this system to include the helical bundle domain (HBD) in addition to the AAA+ ATPase domain (Figure 1A, Table S1). This strategy was informed by our recent work on the homologous norovirus NS3 protein, where preservation of the helical bundle together with the ATPase domain enabled biochemical and structural characterization of a more complete and functionally relevant construct.^12^

**Figure 1:**
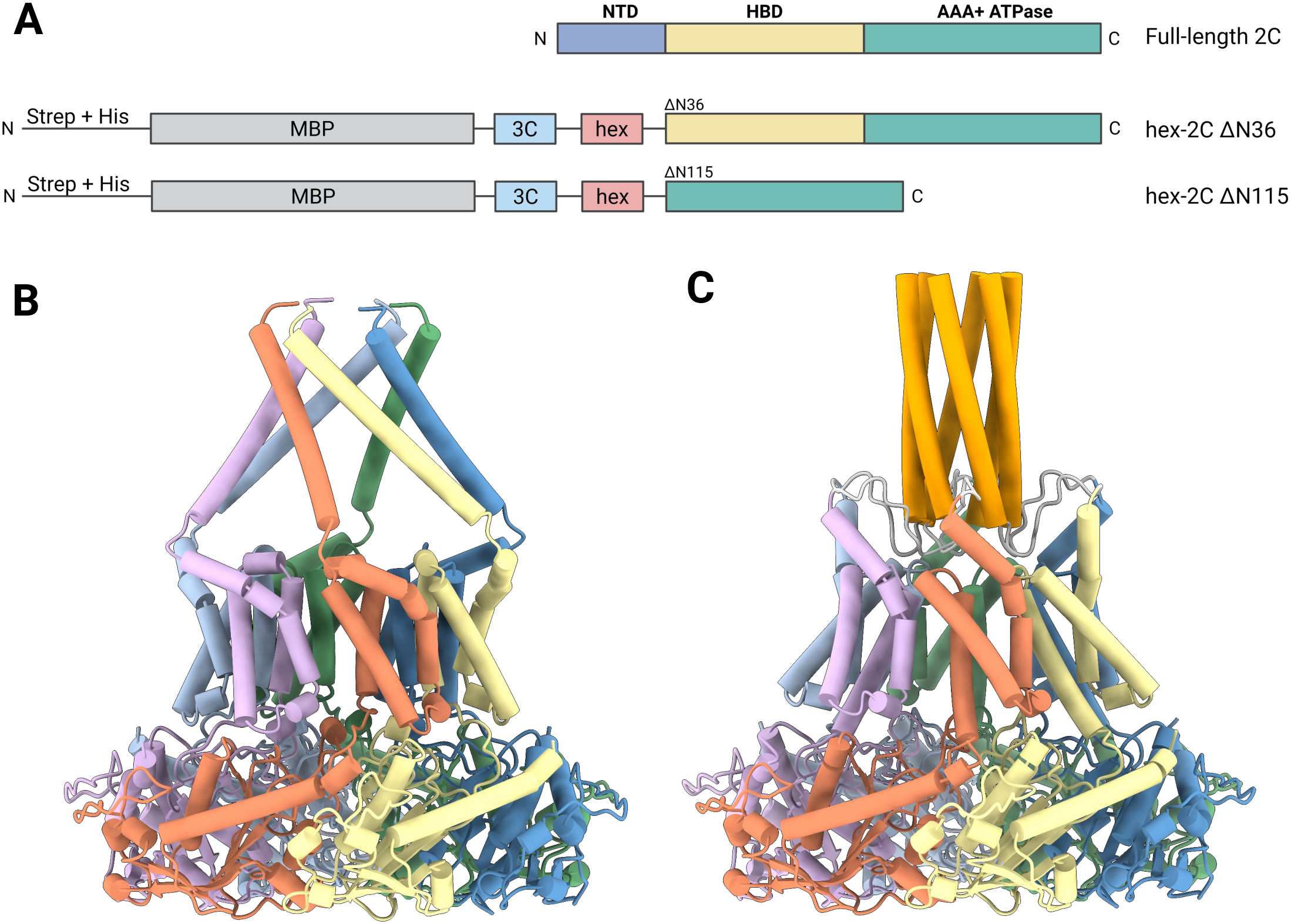
Construct design of engineered 2C hexamers. **(A)** Linear representation of the full-length CV-B3 2C protein (top), which comprises a membrane-associated N-terminal domain (NTD), a helical bundle domain (HBD), and an AAA+ ATPase domain. At the bottom are the linear representations of the engineered hexameric constructs that were used in this study with their corresponding N-terminal deletions (ΔN) indicated. The N-terminal Strep-His-MBP-tag can be cleaved off via the hRV 3C cleavage site. Created in BioRender. **(B)** AlphaFold 3 prediction of six copies of full-length CV-B3 2C depicts the NTD with an amphipathic helix. **(C)** Substitution of the NTD (ΔN36) for a hexamerization domain predicts a comparable fold of CV-B3 2C using AlphaFold 3.

AlphaFold 3 modelling of six copies of full-length CV-B3 2C produced a hexameric model in which each protomer comprises an N-terminal membrane-binding region (NTD), a helical bundle domain (HBD), and the AAA+ ATPase domain (Figure 1B). The N-terminal region contains an amphipathic helix that mediates membrane association but limits the solubility of recombinant full-length 2C in the absence of a membrane environment.^7^ We therefore removed the first 36 amino acids, encompassing the putative membrane-binding segment, while retaining the downstream helical bundle domain (HBD) and ATPase domain.^15^ To promote oligomerization, the deleted N-terminal region was replaced with a cc-hex oligomerization domain^23^, generating the hex-2C ΔN36 construct (Figure 1A,C).

Hex-2C ΔN36 could be expressed and purified as a soluble protein and displayed robust ATPase activity. Its expression, purification profile, and enzymatic activity were comparable to those of the previously characterized hex-2C ΔN115 construct^9^ (Figure S1B–E). Thus, hex-2C ΔN36 provides a soluble and enzymatically active 2C construct that retains the helical bundle together with the AAA+ ATPase domain and was used for subsequent biochemical characterization.

We next applied the same truncation strategy to 2C proteins from other members of the family *Picornaviridae*, guided by sequence alignment (Figure S2A) and structure predictions. Using this approach, we generated soluble, enzymatically active 2C constructs from enterovirus A71 (EV-A71), poliovirus type 1 (PV1), and foot-and-mouth disease virus (FMDV) (Figure S2B, Table S1). ATPase activity of the EV-A71 and PV1 constructs was inhibited by 10 mM guanidine hydrochloride, consistent with the known sensitivity of enterovirus 2C proteins to guanidine.^10,24^ In contrast, the more distantly related FMDV 2C construct showed reduced ATPase activity only at a substantially higher guanidine concentration of 100 mM, consistent with lower sensitivity to this inhibitor.^25^ These constructs therefore provide a tractable biochemical platform for comparative analysis of 2C activity and inhibition across picornaviruses.

### Generation and validation of nanobodies targeting CV-B3 2C

The initial VHH constructs were provided by collaborators at Aix-Marseille Université following immunization with recombinant CV-B3 2C ΔN36, library generation and screening (Figure S3A). Five nanobodies were selected for further characterization: VHH02, VHH11, VHH15, VHH18, and VHH24 (Figures S3B, S4A-C).

Binding of the selected nanobodies was subsequently assessed by ELISA against the two engineered hexameric 2C constructs, hex-2C ΔN36 and hex-2C ΔN115. All five VHHs showed concentration-dependent binding to both constructs with apparent EC50 values in the nanomolar range (Figure 2A-B). Since hex-2C ΔN36 contains both the helical bundle and AAA+ ATPase domains, whereas hex-2C ΔN115 comprises only the shared C-terminal AAA+ ATPase domain, binding to both constructs localizes nanobody recognition to the shared AAA+ ATPase region. In contrast, no comparable binding was observed to the MBP-hex control protein, confirming that recognition was specific to 2C rather than the MBP tag or the hexamerization scaffold (Figure S4D).

**Figure 2:**
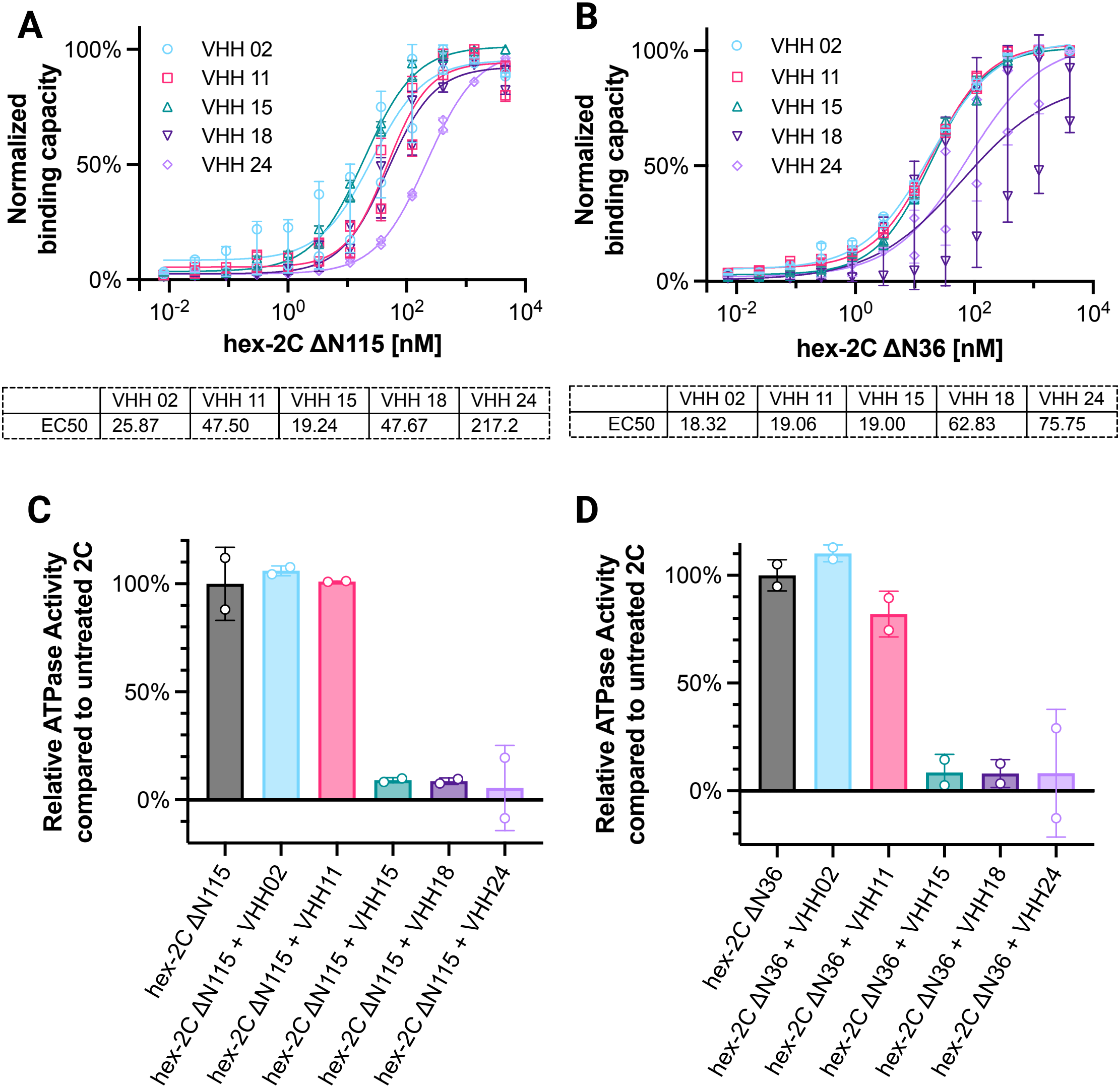
Characterization of five nanobodies against CV-B3 2C. **(A + B)** All five nanobodies (VHHs) confirmed binding in ELISAs to CV-B3 hex-2C ΔN115 (A) and hex-2C ΔN36 (B) in the nanomolar range, indicating a specificity to the C-terminal ATPase domain. The data show a representative result in technical duplicates for each concentration. EC50 values are in nM. **(C + D)** ATPase assays indicate that VHH15, VHH18, and VHH24 inhibit enzyme activity, while VHH02 and VHH11 show no inhibition, for both CV-B3 2C constructs. The data show a representative result in technical duplicates.

### A subset of anti-2C nanobodies inhibits 2C-mediated ATP hydrolysis

To determine whether nanobody binding affected 2C enzymatic activity, we measured ATP hydrolysis by both engineered hex-2C constructs in the presence of each of the five anti-2C nanobodies (Figure 2C,D). VHH15, VHH18, and VHH24 reduced ATPase activity of both constructs, whereas VHH02 and VHH11 had no measurable inhibitory effect. Thus, despite comparable binding of all five nanobodies to 2C, only a subset interfered with ATPase activity, indicating that the 2C complex presents both inhibitory and non-inhibitory nanobody-binding sites.

We therefore prioritized the inhibitory nanobodies for further characterization. VHH15 and VHH18 were highly similar in sequence, including an identical CDR3 loop (Figure S3B), suggesting that they may recognize overlapping or closely related epitopes. As VHH15 was produced and purified less efficiently than VHH18 (Figure S4C), we selected VHH18 as the representative of this pair. VHH18 and VHH24 were subsequently taken forward for epitope-mapping and structural studies to define the molecular basis of 2C inhibition.

### HDX-MS localizes the VHH24 epitope and reveals distal allosteric effects

To map the binding sites of the inhibitory nanobodies on the ATPase domain of 2C, we performed hydrogen-deuterium exchange mass spectrometry (HDX-MS) using cleaved CV-B3 2C ΔN115 (Figure S1A) in the presence or absence of VHH18 or VHH24. Proteolytic digestion of 2C generated 91 traceable peptides, providing 100% sequence coverage with an average redundancy of 7.63 (Figure S5), enabling HDX analysis across the complete 2C construct sequence.

Comparison of VHH24-bound and unbound 2C revealed several peptides with reduced deuterium uptake upon VHH24 binding (Figure S6A-C). Significant protection was observed across all four exchange time points for peptides spanning Y254-K267 and T268-K288 (Figure 3A). In contrast, the adjacent peptides N247-M253 and C281-L303 showed no significant difference in deuterium uptake between the bound and unbound states. These overlapping peptide profiles constrain the VHH24-protected region to Y254-K280 (Figure 3B), localizing it to the zinc finger motif.^4,6^ The AlphaFold 3 model of CV-B3 2C closely matches the previously determined crystal structure^9^, supporting its use for mapping the exchange data (Figure S8). When mapped onto the AlphaFold 3 prediction of hexameric 2C, this protected region lies close to the interface between adjacent 2C protomers (Figure 3C).

**Figure 3:**
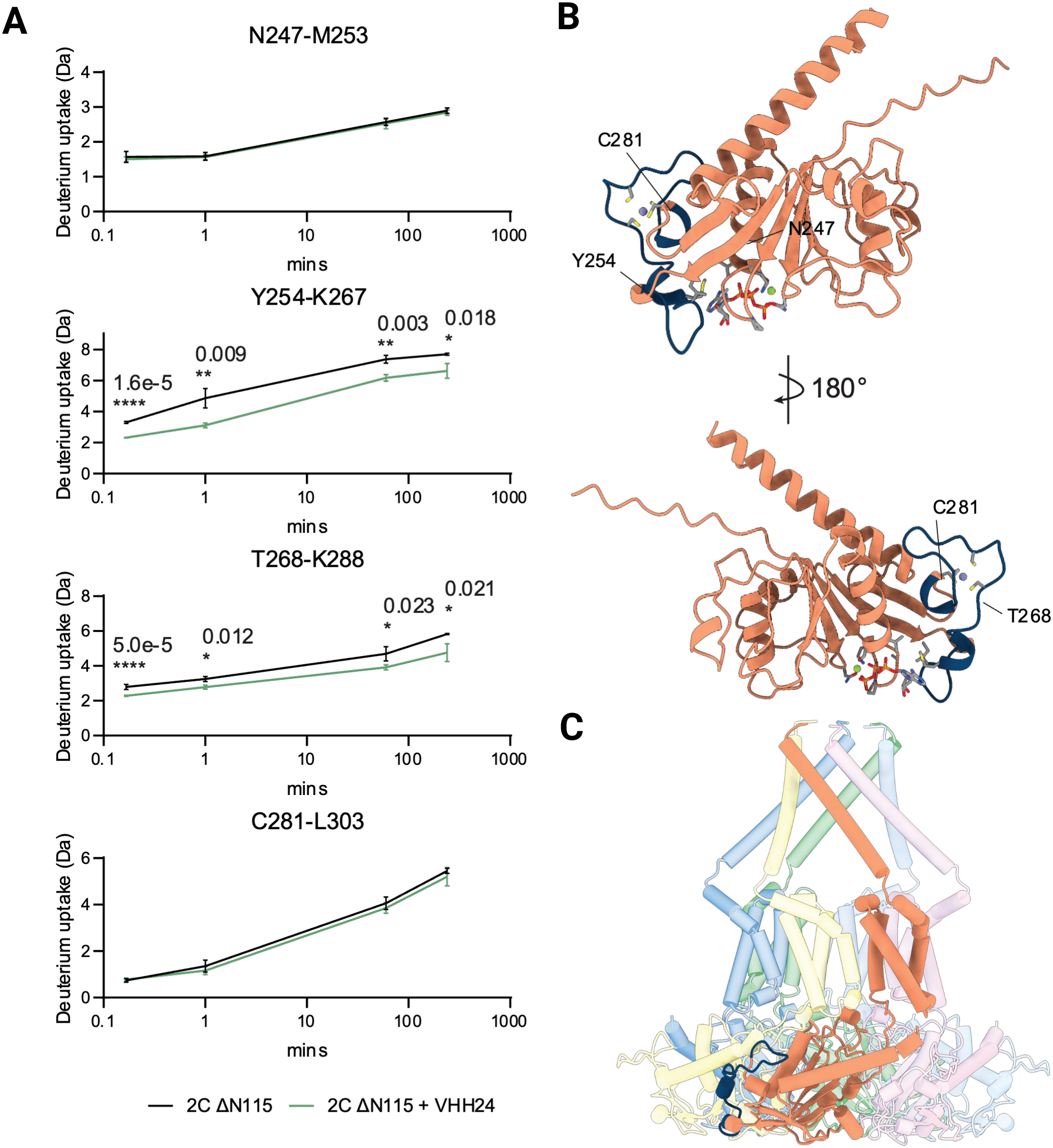
HDX-MS analysis of VHH24 against CV-B3 2C ΔN115 identifies a protected region spanning the residues Y254-K280. **(A)** Uptake plots for four peptides surrounding the identified epitope, with significance annotated where applicable. **(B)** AlphaFold 3 prediction of full-length 2C including an ATP molecule and the Mg (green) and zinc (lavender) ions. The four cysteine side chains complexing the zinc are depicted as sticks. The identified epitope within the residues 254-280 is marked in navy blue, with relevant residues of peptides in (A) labelled. **(C)** AlphaFold 3 prediction of the 2C hexamer with the identified epitope of VHH24 marked in navy blue on the orange protomer, situating it close to the interface between two protomers.

In addition to this localized protection, VHH24 binding resulted in increased deuterium uptake across residues A147-L178 (Figure S6). Notably, this deprotected region overlaps with the allosteric fluoxetine-binding site identified in our previous work.^9^ The increased exchange therefore suggests long-range allosteric crosstalk between the VHH24-binding site and this distal region of the ATPase domain, with VHH24 binding altering the solvent accessibility or conformational dynamics of the previously identified ligand-binding pocket.

HDX-MS therefore localizes VHH24 binding to the zinc finger while revealing conformational changes at a distal allosteric site, illustrating how inhibitory nanobodies can report long-range structural communication within 2C.

### HDX-MS localizes the VHH18 epitope to the C terminus of 2C

We next examined binding of VHH18 to CV-B3 2C ΔN115 by HDX-MS (Figure S7). Comparison of deuterium uptake between bound and unbound 2C revealed a highly localized region of protection at the C terminus (Figure 4). The C-terminal peptide N315-Q329 showed significantly reduced deuterium uptake in the presence of VHH18, most prominently at the early exchange time points of 10 s and 1 min (Figure 4A). An overlapping peptide spanning N315-L327 was also protected, whereas the peptide N315-L324 showed no significant difference between the bound and unbound states. These overlapping peptide profiles localize the onset of VHH18-induced protection to E325 and support a protected region within the C-terminal segment E325-Q329 (Figure 4B).

**Figure 4:**
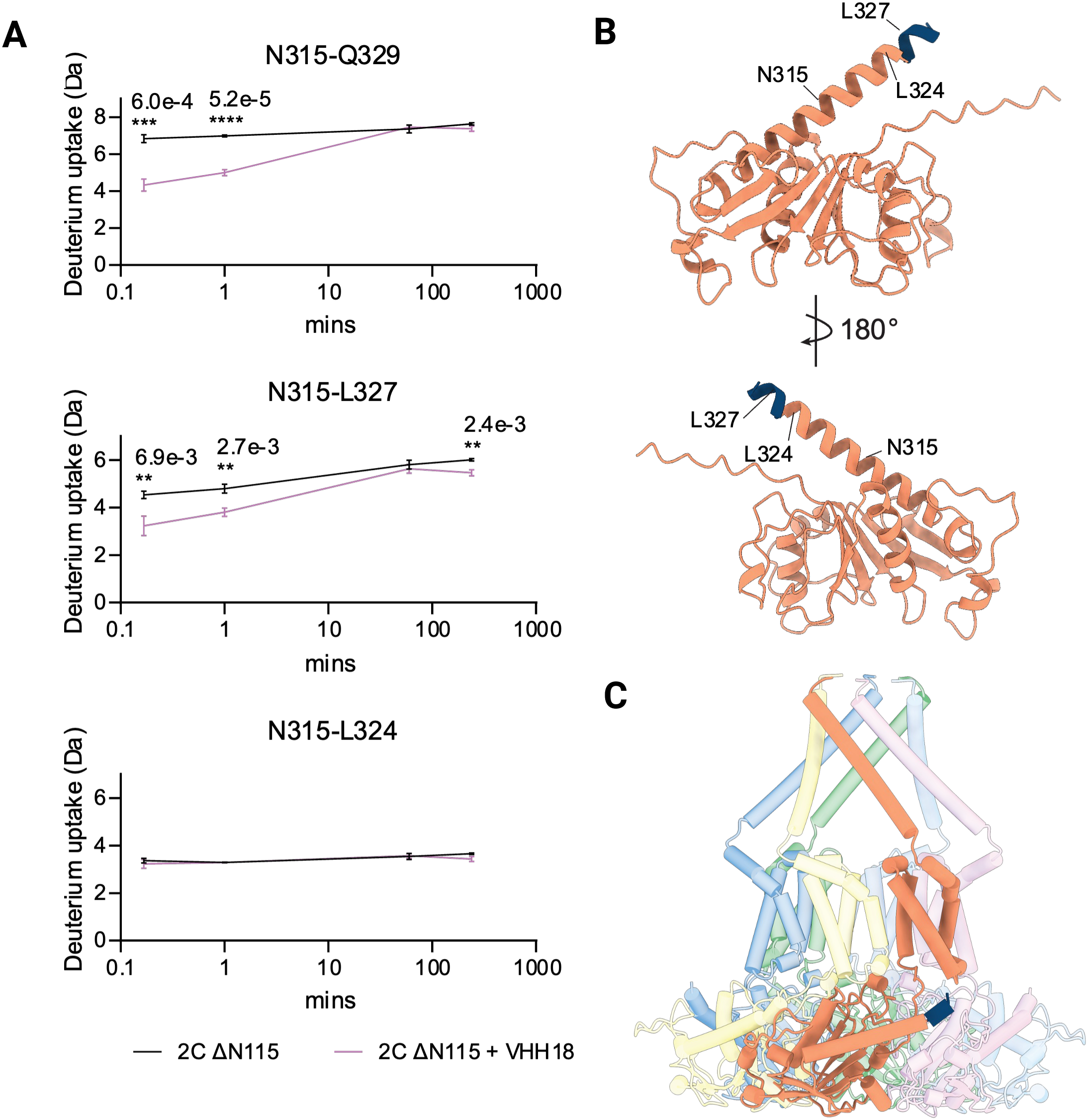
HDX-MS analysis of VHH18 against CV-B3 2C ΔN115 identifies a protected region spanning the last five residues E325-Q329. **(A)** Uptake plots for three peptides surrounding the identified epitope, with significance annotated where applicable. **(B)** AlphaFold 3 prediction of full-length 2C with the identified epitope marked in navy blue, with relevant residues of peptides in (A) labelled. **(C)** AlphaFold 3 prediction of hexameric 2C with the identified epitope of VHH18 marked in navy blue on the orange protomer.

When mapped onto the AlphaFold 3 prediction of hexameric 2C, the VHH18-protected region lies at the interface between adjacent protomers (Figure 4C). In this model, the C terminus of one 2C protomer extends towards a pocket on the neighboring subunit, placing the VHH18-binding site within a region potentially involved in interprotomer contacts.

To independently validate the HDX-MS assignment, we generated a 2C ΔN115 construct lacking the final ten amino acids (2C ΔN115-ΔC10, Figure S1A) and assessed its interaction with legoVHH18 by size-exclusion chromatography (SEC). Whereas VHH18 formed a complex with 2C ΔN115, VHH18 and 2C ΔN115-ΔC10 eluted as separate species following co-incubation, as confirmed by SDS-PAGE analysis of the corresponding fractions (Figure S9). Deletion of the C-terminal residues therefore abolished detectable nanobody binding, independently supporting localization of the VHH18 epitope to the C terminus.

These results identify the last five amino acids of the C-terminus of CV-B3 2C as the binding site of the inhibitory nanobody VHH18 and establish this region as an inhibitory site within the 2C complex.

### AlphaFold 3 and cryo-EM provide structural insight into the conserved VHH18 epitope

To understand the molecular basis for the 2C:VHH18 interaction, we first used AlphaFold 3 to model VHH18 in complex with a peptide comprising the C-terminal nine residues of 2C (G321-Q329). Independent predictions consistently placed the 2C-derived peptide against the antigen-binding surface of VHH18, in agreement with the HDX-MS and truncation data (Figures 5A, S10). The top-ranked AlphaFold 3 model predicts that VHH18 recognizes the C-terminus of 2C through a composite paratope comprising CDR1, CDR2, CDR3, and the framework 3 (FR3) loop (Figure 5B). The peptide adopts an extended conformation, forming a backbone hydrogen bond between L327 and I31 of VHH18. L327 and F328 contribute most prominently to the interface, burying 152 Å² and 174 Å², respectively, while L324 interacts with R100 in CDR3. E325 is predicted to form a salt bridge with R54 located in CDR2, and additional interactions involve the backbone of E325 with H32 and the backbone amide of Q329 with N73. This binding mode was consistent across all five AlphaFold 3 models, which showed high interface confidence (ipTM 0.82-0.84; Figure S10).

**Figure 5:**
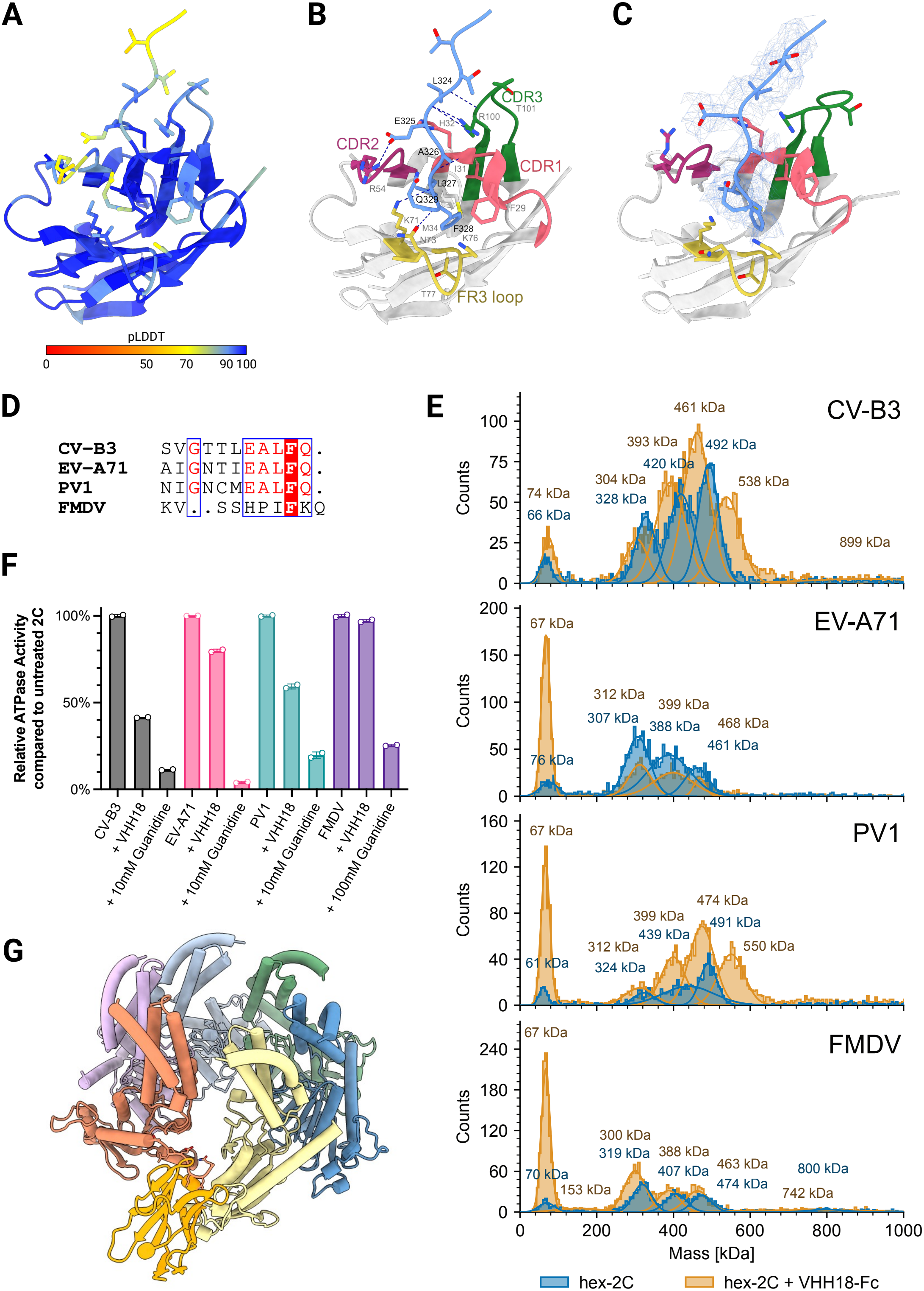
VHH18 binds to the C-terminus of 2C. **(A)** The top-ranked AlphaFold 3 model (model 0) of legoVHH18 in complex with CV-B3 2C residues 321–329, colored by pLDDT; all five models are shown in Figure S10. **(B)** Interaction details in model 0, in the same view as (A). The VHH18 framework is light grey, with CDR1 (rose), CDR2 (purple), CDR3 (green) and the FR3 loop (yellow) highlighted (CDRs were defined according to IMGT; VHH18 residues numbered sequentially, see Figure S11A); the 2C peptide is cornflower blue. Hydrogen bonds, including the predicted Arg54-Glu325 salt bridge, are shown as blue dashed lines; nanobody residues within 4 Å of the peptide are shown as sticks. **(C)** Cryo-EM structure of legoVHH18 bound to the 2C peptide (within the ternary complex), in the same view and colors as (B). The sharpened map (3.75 Å) is shown as mesh within 2.2 Å of the 2C peptide, contoured at 4× r.m.s. Processing and validation are shown in Figures S12 and S13 and Table S2. **(D)** Sequence alignment of 2C proteins from CV-B3, EV-A71, PV 1, and FMDV shows a conserved C-terminus across EV-species but not with FMDV. **(E)** Mass photometry data show a mass shift upon addition of VHH18-Fc to hex-2C ΔN36 of CV-B3 and PV1, indicating binding. No such mass shift was observed for EV-A71 and FMDV. **(F)** Inhibition of ATPase activity by VHH18 supports C-terminal binding across EV-species, while FMDV shows no inhibition. The data show a representative result in technical duplicates. **(G)** Model of VHH18 bound to a putative split lock-washer arrangement of hexameric CV-B3 2C, generated by superposing the AAA+ ATPase and helical bundle domains of CV-B3 2C onto the corresponding domains of each protomer of the norovirus NS3 cryo-EM structure.^12^ One VHH18 molecule (orange) is bound to the C terminus of the protomer at the oligomeric seam.

We next attempted to experimentally validate the molecular mechanism of the predicted interaction by X-ray crystallography but were unable to obtain crystals of 2C:VHH18 complexes suitable for structure determination. We therefore turned to single-particle cryo-EM. Because the 2C:VHH18 complex is too small for straightforward cryo-EM analysis, we adapted the previously described Legobody approach to increase its effective molecular mass.^26^ VHH18 was modified at selected framework positions (D14A and I57T) to make it compatible with the Legobody scaffold, generating legoVHH18 (Figure S11A). The modified nanobody retained both binding to 2C and inhibition of ATPase activity (Figure S11B-D). We subsequently assembled a ternary complex comprising 2C ΔN115, legoVHH18, and the Fab scaffold component, which was confirmed by size-exclusion chromatography and SDS-PAGE (Figure S11E-F) and used for cryo-EM analysis.

Single-particle cryo-EM analysis of the 2C:legoVHH18:Fab complex yielded reconstructions of the Fab alone and the ternary complex at global resolutions of 3.80 Å and 3.75 Å, respectively (Figures S12 and S13). In the ternary complex, the Fab and VHH regions were better resolved than 2C (∼4.4 Å), limiting de novo atomic modelling of the latter. Nevertheless, peptide-like density was observed adjacent to the VHH18 CDRs, accommodating the AlphaFold 3-predicted C-terminal peptide (Figure 5C). Following superposition on VHH18, the cryo-EM-fitted peptide showed close agreement with the AlphaFold 3 prediction for L324-Q329 (Cα deviations of 0.6-1.6 Å), whereas the preceding residues G321-T322 deviated more substantially (5.4-5.5 Å). These observations support a common C-terminal binding core comprising L324-Q329, while the N-terminal portion of the peptide remains less well defined. Although the local resolution precludes unambiguous assignment of individual atomic interactions, the observed density provides additional structural support for VHH18 recognition of the extreme 2C C terminus.

Sequence comparison showed that the C-terminal region encompassing the VHH18 epitope is conserved among the enterovirus 2C proteins examined (CV-B3, EV-A71, and PV1) but diverges in the more distantly related FMDV 2C (Figure 5D). We therefore asked whether conservation of this region was associated with broader VHH18 binding and inhibition. To assess binding across the 2C panel, we generated a VHH18-Fc fusion to increase the mass difference associated with complex formation and analyzed the samples by mass photometry (Table S1). For CV-B3 and PV1, addition of VHH18-Fc shifted the predominant mass populations towards higher masses, consistent with binding of approximately one VHH18-Fc species per 2C oligomer (Figure 5E). This apparent stoichiometry is compatible with the asymmetric, split lock-washer-like architecture established for norovirus NS3 oligomers^12^ and reported for FMDV 2C hexamers^13^, in which a single C-terminal epitope may be exposed at the oligomeric seam and accessible for VHH18 binding. No clear mass shift was detected for EV-A71 or FMDV under the same conditions.

We next assessed the effect of VHH18 on ATPase activity across the 2C panel. VHH18 inhibited ATP hydrolysis of CV-B3, EV-A71, and PV1 2Cs, whereas no inhibition was observed for FMDV 2C (Figure 5F). PV1 retained approximately 60% ATPase activity in the presence of VHH18, consistent with the binding observed by mass photometry. EV-A71 showed a weaker inhibitory response, retaining approximately 80% activity, which may explain why complex formation was not readily resolved by mass photometry under these conditions.

These findings support recognition of the C-terminal helix of 2C by VHH18 and indicate conservation of a C-terminal inhibitory epitope among the enteroviruses examined. The absence of inhibition of the more divergent FMDV 2C further supports a relationship between conservation of this VHH18-binding region and susceptibility to VHH18-mediated inhibition.

## DISCUSSION

In this study, we used nanobodies as molecular probes to identify inhibitory sites on the CV-B3 2C ATPase domain. Although all five selected nanobodies bound the engineered 2C constructs, only three inhibited ATP hydrolysis, demonstrating that nanobody binding does not necessarily interfere with enzymatic activity. We subsequently characterized the binding regions of two inhibitory nanobodies, VHH18 and VHH24, using HDX-MS and complementary biochemical and structural approaches. These analyses identified two distinct inhibitory regions and provided insight into how nanobody binding may influence 2C function.

HDX-MS localized the VHH24-protected region to the zinc finger. When mapped onto the predicted 2C hexamer, this region lies close to the interface between adjacent protomers, suggesting that VHH24 may interfere with intersubunit interactions required for ATPase activity. Notably, VHH24 binding also increased deuterium uptake in a distal region overlapping the previously identified allosteric fluoxetine-binding pocket.^9^ This suggests that VHH24 binding induces conformational changes beyond its immediate epitope, consistent with allosteric communication within the 2C ATPase domain at the interface of protomers. Although the underlying mechanism remains unclear, these observations indicate that engagement of one region of 2C can affect the conformational dynamics of another. Such coupling may be particularly important for an oligomeric ATPase in which coordinated conformational changes between neighboring protomers are required for enzymatic activity.

In contrast, VHH18 recognizes the end of the C-terminal helix of 2C, as demonstrated by HDX-MS and loss of VHH18 binding upon deletion of the terminal ten residues. AlphaFold 3 modelling predicted an interaction between VHH18 and the C-terminal peptide, which was further supported by our cryo-EM reconstruction. Previous structural studies established that the C-terminal helix of enterovirus 2C engages a complementary pocket on a neighboring protomer and that this interaction contributes to oligomerization and ATPase activity.^4^ Furthermore, peptides derived from the C-terminal helix have been shown to inhibit 2C function by competing for this pocket.^5^ Our findings provide a complementary mode of targeting this interface. Rather than mimicking the C-terminal helix to occupy its binding pocket, VHH18 recognizes the native C-terminal region itself in an extended conformation. These observations suggest that this interprotomer interaction is susceptible to inhibition from either side of the interface. VHH18 binding may therefore interfere with C-terminal engagement required for ATPase activity, although disruption of oligomerization has not been directly demonstrated.

Interestingly, the C terminus of enterovirus 2C is also recognized by the host E3 ubiquitin ligase TRIM7, which binds peptides containing a terminal glutamine and has been shown to restrict enterovirus replication through degradation of the 2BC precursor.^27,28^

The VHH18 epitope is largely conserved among the enterovirus 2C proteins, consistent with inhibition of ATPase activity in CV-B3, EV-A71, and PV1. In contrast, VHH18 did not inhibit the more divergent FMDV 2C protein. Differences in susceptibility may reflect sequence variation outside the core epitope or differences in the conformational dynamics and accessibility of the C-terminal region. Indeed, truncated 2C proteins from different picornavirus species exhibit varying intrinsic oligomerization properties, often existing as monomers or dimers in the absence of the native N-terminal region or an engineered hexamerization domain.^4,6,9,29,30^ These observations raise the possibility that the C-terminal epitope is differentially exposed across 2C proteins or oligomeric states, thereby influencing VHH18 binding and inhibition. Interestingly, a similar role for conformational accessibility has been proposed for the allosteric fluoxetine-binding pocket, which is relatively conserved among enteroviruses despite marked differences in inhibitor susceptibility between 2Cs of EV-B and EV-D species and those of EV-A and EV-C ones.^9,31^ This suggests that differences in the conformational dynamics of 2C, rather than sequence conservation alone, may influence susceptibility to inhibitors targeting distinct regions of the protein.

Mass-photometry analysis further suggested an apparent stoichiometry of approximately one VHH18-Fc molecule per CV-B3 or PV1 2C oligomer. This observation is compatible with an asymmetric oligomeric architecture in which only one C-terminal epitope is fully accessible. We previously observed hook-shaped oligomers for CV-B3 2C in the presence of ATPγS, consistent with an accessible C-terminus.^9^ Our more recent structural studies of homologous norovirus NS3 protein revealed a split lock-washer hexamer characteristic of ATP-driven molecular motors, while a recent FMDV 2C preprint reported a similar asymmetric arrangement of an RNA-bound hexamer.^12,13^ In such assemblies, binding of a single nanobody at an exposed interprotomer interface could potentially interfere with coordinated ATPase activity (Figure 5G). However, the oligomeric arrangement of the native full-length enterovirus 2C and the precise mechanism of VHH18-mediated inhibition remain unresolved.

Beyond mapping inhibitory sites, this work provides a set of tools for investigating 2C functions. Our soluble, enzymatically active 2C oligomers provide experimentally tractable systems for biochemical and structural analysis, and for discovery and evaluation of inhibitors across different picornavirus species. In parallel, the nanobodies offer molecular probes to investigate 2C functions, and potentially facilitate structural studies by acting as protein fiducials. While not tested in this study, they may also prove useful as affinity reagents for cellular imaging by immunofluorescence microscopy or pull-down experiments.

Limitations of this work also need to be considered. As with earlier studies, our experiments rely on truncated 2C proteins, including for llama immunization, and additionally contain artificially stabilized hexamers, which may not faithfully recapitulate the architecture and dynamics of membrane-associated 2C during infection. Additionally, HDX-MS does not unambiguously identify direct binding contacts, and the limited local resolution of the VHH18-bound peptide in the cryo-EM reconstruction constrains atomic interpretation, although it agrees with the AlphaFold 3 prediction. Future studies should focus on the full-length complex in its membrane-embedded context. While challenging, such studies will be important for establishing whether the inhibitory regions of 2C identified here can be exploited to interfere with its incompletely understood biological function.

## CONCLUSION

In this study, we used nanobodies to identify two distinct inhibitory regions of the CV-B3 2C ATPase domain. The VHH24 binding region, identified by HDX-MS, encompasses the zinc finger motif and induced distal conformational changes consistent with intradomain crosstalk. Through integrative structural analysis, we additionally identified a conserved C-terminal epitope bound by VHH18, which inhibits ATPase activity across multiple enterovirus 2C proteins. Collectively, these data demonstrate the utility of nanobodies to probe 2C functions and, together with the engineered ATPase-active oligomers, provide a toolkit for mechanistic studies and future antiviral discovery.

## METHODS

### Reagents

S-Fluoxetine (SFX) and Guanidine hydrochloride (Gua) were prepared in DMSO as 10 mM and 2 M stock solutions, respectively. Unless otherwise stated, all buffers were prepared using analytical-grade reagents and filtered before use.

### 2C construct designs and cloning

The protein constructs were generated in pET-28b-based bacterial expression vectors. The Coxsackievirus B3 (CV-B3) 2C ΔN36 construct contains residues 37-329 of CV-B3 Nancy strain, whereas the 2C ΔN115 construct contains residues 116-329^9^ and 2C ΔN115-ΔC10 refers to a ΔN115 construct lacking the last 10 amino acids. For Enterovirus A71 (A71) substrain BrCr-TR 2C and for Poliovirus Type 1 strain Mahoney 2C ΔN36-constructs were used, while Foot-and-Mouth-Disease-Virus (FMDV) strain O1K was truncated at ΔN34 (Figure S2A). To generate engineered hexameric constructs, a codon-optimized parallel coiled-coil hexamerization sequence (cc-hex)^23^, followed by a 10-amino-acid linker^32^, was inserted N-terminal to the 2C coding sequence. The constructs also contain an N-terminal Strep-His₆-MBP tag followed by a human Rhinovirus (HRV) 3C protease cleavage site to facilitate expression, purification, and cleavage. A negative control protein was generated by deleting the 2C coding sequence from the MBP-hex-2C ΔN36 construct, leaving the non-2C scaffold elements intact (MBP-hex) (Figures 1A and S1A, Table S1).

### Production and purification of engineered hexameric 2C proteins

The hexameric constructs were expressed as previously reported.^9^ Briefly, *E. coli* BL21 Rosetta (DE3) were grown in LB medium containing kanamycin and chloramphenicol at 37 °C. Protein expression was induced with 0.5 mM IPTG for 16 h at 18 °C. Cells were harvested by centrifugation and resuspended in lysis buffer containing 50 mM TRIS-HCl pH 8.0, 300 mM NaCl, 10 mM imidazole, 5% glycerol, 0.1% Triton X-100, 1 mM MgCl₂, 0.25 mg/mL lysozyme, EDTA-free protease inhibitors, and 10 µg/mL DNase I. Cells were lysed by sonication and clarified by centrifugation. The soluble fraction was incubated with Ni-NTA resin, washed sequentially with low- and intermediate-imidazole buffers, and eluted with buffer containing 500 mM imidazole. Eluted proteins were concentrated and further purified by size-exclusion chromatography (SEC) using a Superose 6 Increase 10/300 GL column equilibrated in 10 mM HEPES pH 7.5, 150 mM NaCl, and 10 mM MgCl₂. Fractions containing the desired hexameric 2C species were pooled, concentrated, aliquoted, flash-frozen, and stored at −80 °C.

### Production and purification of CV-B3 2C ΔN115 and ΔN115-ΔC10

Monomeric CV-B3 2Cs were expressed and initially purified by Ni-NTA affinity chromatography as described above. The eluted protein was incubated with human Rhinovirus (HRV) Type 14 3C protease overnight at 4 °C during dialysis against 50 mM TRIS-HCl pH 8.0, 300 mM NaCl, and 1 mM MgCl_2_ with 1 mM DTT. The cleaved protein was purified by size-exclusion chromatography using a Superose 6 Increase 10/300 GL column equilibrated in 50 mM TRIS-HCl pH 8.0, 300 mM NaCl, and 1 mM MgCl₂. Fractions containing monomeric 2C were pooled, concentrated, aliquoted, flash-frozen, and stored at −80 °C.

### Selection of VHH against CV-B3 2C protein

The CV-B3 2C coding sequence corresponding to amino acid residues 37-329 (ΔN36) was cloned into the pmCox 20A expression vector, generating a construct encoding an N-terminal hexahistidine-tagged thioredoxin fusion protein (His_6_-Trx) followed by a tobacco etch virus (TEV) protease cleavage site, thereby enabling affinity purification and subsequent removal of the tag. Protein production, purification, and tag removal were performed as described previously.^14^ The purified protein was used for llama immunization. The initial VHH constructs were provided by collaborators at Aix-Marseille Université and were obtained through llama immunization, VHH library generation, and screening following the previously described protocol^33^, leading to the selection of five independent VHHs that specifically recognize CV-B3 2C ΔN36 (Figure S3).

### Cloning, Production, and Purification of anti-2C nanobodies

The five VHH coding sequences were cloned into pHEN6 vectors for recombinant bacterial expression, with an N-terminal pelB signal peptide for periplasmic localization and a C-terminal His_6_-tag for affinity purification. Legobody-adapted VHH variants (herein referred to as “legoVHH”) were generated by site-directed mutagenesis of framework residues required for interaction with the Legobody scaffold^26^ (Figure S11A).

Four nanobodies were expressed in *E. coli* BL21 (DE3), while VHH15 was expressed in *E. coli* BL21 Rosetta (DE3), due to better yield. Bacteria were grown at 37 °C in LB medium containing ampicillin, with chloramphenicol included for Rosetta strains. Induction occurred at an OD_600_ between 0.5 and 0.9 with 0.5 mM IPTG, and cultures were grown at 28 °C for 16 h. Cells were harvested by centrifugation and resuspended in cold 200 mM Tris-HCl pH 8.0, 0.5 mM EDTA, and 500 mM sucrose (TES buffer). Periplasmic proteins were released by osmotic shock following addition of double the amount of cold diluted TES buffer (1:3). After incubation on ice for 1-2 h, the periplasmic fraction was clarified by centrifugation at 25,000 g for 30 min at 4 °C and purified by Ni-NTA affinity chromatography. In short, 1 ml of NTA beads was equilibrated with lysis buffer before they were incubated with the supernatant for 1 h at 4 °C while rolling. Beads were washed twice, first 50 mM Tris-HCl pH 8.0, 300 mM NaCl, and 10 mM imidazole was used, and then the imidazole concentration was increased to 50 mM for the second wash step. Elution occurred in two steps, first with 250 mM imidazole, and then with 500 mM imidazole. Eluted nanobodies were concentrated before further purification by size-exclusion chromatography (SEC) using a Superdex 200 Increase 10/300 GL column (Cytiva) equilibrated in 10 mM HEPES pH 7.5, 150 mM NaCl, and 10 mM MgCl_2_. Purified VHHs were concentrated, aliquoted, flash-frozen, and stored at −80 °C.

VHH-Fc constructs were cloned into pFUSEss vector using a mammalian codon-optimized version of the VHH gene. The recombinant protein was expressed in 293F suspension cells and subsequently purified using Protein A beads. In short, vector-DNA was transfected with 3 µg/ml PEI into cells and induction of expression was initiated the following day with 0.5% primatone peptone and 2.25 mM valproic acid. After 4-6 days of incubation at 37 °C while shaking, the cells were harvested by centrifugation at 2,000 g for 15 min. Per 50 mL supernatant, 100 µL Protein A beads and 1 mL 1 M Tris-HCl pH 8.0 were added and incubated with rotation overnight at 4 °C. Beads were collected by centrifugation, transferred to the column, and washed three times with PBS^-/-^, before the protein was eluted multiple times with 35 µL of 0.1 M citric acid pH 2 into reaction containers prepared with 200 µL of 3 M Tris-HCl pH 8.8. Purified VHH-Fcs were concentrated, aliquoted, flash-frozen, and stored at −80 °C.

### Enzyme-linked immunosorbent assay (ELISA)

MaxiSorp 96-well plates were coated overnight at 4 °C with 100 µL of 1 µg/mL VHH diluted in DPBS. Plates were washed twice with DPBS and blocked for 2 h at 37 °C with blocking buffer containing 2% BSA and 0.05% Tween-20 in DPBS. Serial dilutions in 100 µL of hex-2C ΔN36, hex-2C ΔN115, or MBP-hex as negative control protein were added to the wells and incubated for 1 h at 37 °C. Unbound protein was washed away with DPBS. Bound protein was detected using anti-StrepMAB-classic HRP antibody diluted 1:2000. After washing, TMB substrate was added, the reaction was stopped with sulfuric acid, and absorbance was measured at 450 nm. Experiments were run in technical duplicates. Binding curves were approximated in GraphPad Prism using a non-linear regression calculation to model a sigmoidal curve with four-parameter logistic (4PL), to obtain apparent EC_50_ values.

### ATPase activity assay

The release of inorganic phosphate by 2C-mediated ATP hydrolysis was measured using the Malachite Green Phosphate Assay Kit (Sigma-Aldrich) for an end-point reaction evaluation after 1 h, as previously reported^9^ with minor changes. In brief, reactions were always performed in 50 µL volumes containing either 1 µM or 250 nM recombinant 2C protein and 1 mM ATP in a reaction buffer containing 10 mM HEPES pH 7.5, 150 mM or 25 mM NaCl, 10 mM MgCl_2_, and 1 mM DTT. For inhibition assays, VHHs were added in a 5-fold excess concentration, or Guanidine hydrochloride at the indicated concentration. Reactions were incubated for 1 h at 37 °C and then diluted with water 4-fold for the 1 µM setup or 16-fold for the 250 nM setup before using them in the malachite green assay in a 96-well plate according to manufacturer’s protocol. After color development of 30 min at room temperature, the absorbances were read at 630 nm on a microplate reader (FLUOstar Omega). Reactions were run in technical duplicates. Phosphate concentrations were calculated from a phosphate standard curve.

### Hydrogen-deuterium exchange mass spectrometry (HDX-MS) sample preparation, data acquisition and analysis

HDX-MS was used to map the binding sites of VHH18 and VHH24 on the soluble ATPase-domain fragment (2C ΔN115) of CV-B3 2C. Before deuterium labeling, 2C was incubated with or without nanobody on ice for at least 30 min. Each injection contained 90 pmol 2C, with a two-fold excess (i.e. 180 pmol) of VHH for the nanobody-bound condition. Deuterium exchange was initiated by dilution into deuterated buffer consisting of 25 mM HEPES and 150 mM NaCl, pH 7.4. Samples were incubated on ice for a timecourse of 10 s, 1 min, 1 h, and 4 h before quenching to a final concentration of 2 M urea, 100 mM TCEP in 0.1% formic acid, pH 2.5. Online digestion was performed using a POROS nepenthesin-1 protease column (Affipro). Peptides were trapped on an Acquity UPLC BEH C18 trapping column followed by analytical separation on an Acquity UPLC BEH C18 analytical column (Waters) using a 10-min water/acetonitrile gradient containing 0.1% formic acid using a nanoAcquity HDX chamber cooled to 0.5 °C, binary pump, and auxiliary pump (Waters). Spectra were acquired using a Waters Xevo G2 QTof.

A coverage map of CV-B3 2C was made by running 120 pmol of non-deuterated protein over the LC-MS setup and using ProteinLynx Global Server 3.0 (Waters) to database search the resulting MS files and generate a peptide list. HDX-MS data were processed using DynamX 3.0. Criteria for a peptide to be included for downstream analysis were a minimum peptide length of four amino acids, a minimum intensity threshold of 1000, and detection in at least two of three runs. Peptide spectra were manually inspected before downstream analysis. Differential uptake between apo 2C and nanobody-bound 2C was analyzed using an independent-samples t-test, with significance set at P<0.05. Significance asterisks are as follows: * for p≤0.05, ** for p≤0.01, *** for p≤0.001, and **** for p≤0.0001. Significant peptides were mapped onto the AlphaFold 3 prediction of monomeric or hexameric, full-length CV-B3 2C using ChimeraX. Heatmaps, coverage maps, Woods plots and coloring scripts for ChimeraX were made using the webserver of HDgraphiX.^34^

### Mass photometry

Mass photometry measurements were carried out on a OneMP mass photometer (Refeyn Ltd) running AcquireMP. To prepare sample carriers, microscopy glass coverslips (24 mm × 50 mm, Paul Marienfeld GmbH) were sonicated in isopropanol for 10 min, then rinsed with MilliQ and sonicated in MilliQ for 10 min, repeating for a total of 3 sonication rounds in each. The coverslips were then dried using a clean N_2_ stream and a clean CultureWell gasket (Grace Biolabs) was applied. Mass calibration was done using a mixture of IgG halfbodies (73 kDa), IgG1 (149 kDa), apoferritin (513 kDa), and IgM (967 kDa).

To test VHH18 binding to 2C, 2 µM VHH18-Fc was incubated for at least 30 min with a 4-fold molar excess of each hex-2C species. Fc-constructs were used to make the measurements amenable to mass photometry as VHH18 is too low in mass for these experiments. The samples were further diluted 8 times immediately before applying on the coverslip for the measurements. First, a droplet of 12 µl of buffer was pipetted on the slide to find focus, after which 3 µl of sample was added for the measurement. Final concentrations were about 50 nM for VHH18-Fc. Samples were measured for 60 s and analyzed using DiscoverMP (v2025 R1) by applying the calibration curve mentioned earlier.

### Ternary complex assembly

Fab_8D3_2 was expressed as previously reported.^26^ For assembly of the ternary complex (the legobody complex without MBP_PrA/G), 5 nmol Fab_8D3_2 and 7.5 nmol legoVHH18 were mixed on ice for 30 min, before 10 nmol 2C ΔN115 (CV-B3) was added and incubated on ice for another 30 min. The complex was purified by size-exclusion chromatography using a Superdex 200 Increase 10/300 GL column equilibrated with 25 mM HEPES pH 7.4 and 150 mM NaCl. All peak fractions were analyzed by SDS-PAGE, and the fractions with the intact whole complex (peak 1) pooled, concentrated, and frozen until used for electron microscopy.

### Cryo-EM sample preparation

Initial cryo-EM experiments indicated destabilization of the 2C ΔN115:legoVHH18:Fab complex at the air–water interface. To address this, we employed graphene oxide-coated grids, following troubleshooting strategies described for cryo-EM-based epitope mapping.^35^ Quantifoil R1.2/1.3 holey-carbon grids were coated with graphene oxide using a protocol adapted from Martin et al.^36^. Briefly, graphene oxide was diluted to 0.2 mg/mL, clarified by centrifugation, and applied to glow-discharged grids. Following incubation, excess graphene oxide was removed, and the grids were washed with water and air-dried. A 3 µL aliquot of purified 2C ΔN115:legoVHH18:Fab complex at 0.02 mg/mL was applied to each coated grid and vitrified using a Vitrobot Mark IV (Thermo Fisher Scientific).

### Cryo-EM data collection

Cryo-EM data were collected on a Glacios transmission electron microscope (Thermo Fisher Scientific) operated at 200 kV and equipped with a Selectris energy filter (10 eV slit width) and a Falcon 4i direct electron detector. Movies were acquired in electron-event representation (EER) mode using EPU 2 software at a nominal magnification of 130,000×, corresponding to a pixel size of 0.90 Å. In total, 4,056 movies were collected over a nominal defocus range of −0.2 to −2.9 µm, with a total exposure of approximately 51.5 e⁻/Å² over 6.7 s.

### Cryo-EM image processing

Cryo-EM data were processed using cryoSPARC v4.5.3^37^ and RELION 5.0^38^, as outlined in Figure S12. Electron event representation (EER) movies were grouped into 50 fractions, followed by patch motion correction and dose weighting using a total exposure of 51.5 e⁻/Å². Contrast transfer function (CTF) parameters were estimated using patch CTF estimation. Following micrograph curation, 3,805 of the 4,056 micrographs were retained for further processing. Particles were selected by template-based picking, extracted, and subjected to reference-free two-dimensional (2D) classification. Selected particles were further sorted by successive rounds of heterogeneous refinement using reference volumes of the full ternary complex (2C ΔN115, legoVHH18, and Fab_8D3_2) and Fab_8D3_2 alone, together with four ab initio reconstructions as decoys.

Particles corresponding to the full complex and Fab were re-extracted at a pixel size of 1.0714 Å and subjected to separate rounds of non-uniform refinement in cryoSPARC. Both particle sets were subsequently transferred to RELION using pyem^39^ for further three-dimensional (3D) classification without alignment and refinement with Blush regularization.^40^ All refinements were performed without imposed symmetry (C1) and using independent half-sets. Final reconstructions of the ternary complex and Fab alone were obtained from 157,504 and 52,581 particles, respectively.

The final maps were sharpened using B factors of −119.4 Å² (full complex) and −90.1 Å² (Fab), yielding global resolutions of 3.75 Å and 3.80 Å, respectively, based on the gold-standard Fourier shell correlation (FSC) 0.143 criterion. Local resolution was estimated in RELION (Figures S12 and S13).

### Structure prediction

Structural models were generated using AlphaFold 3^41^ via the AlphaFold Server. Fab_8D3_2^26^ was predicted from its heavy- and light-chain sequences, while legoVHH18 was modelled in complex with a peptide comprising residues 321-329 of CV-B3 2C. The five predicted legoVHH18-peptide models were superposed on the VHH18 C_α_ atoms to assess the consistency of the predicted binding mode. The top-ranked model was used for structural interpretation and interface analysis (Figure 5B).

Model confidence was assessed using predicted local distance difference test (pLDDT), interface predicted template modelling (ipTM) and predicted aligned error (PAE) scores. To assess confidence in the placement of the peptide relative to VHH18, PAE values for individual peptide residues were averaged across VHH18 alignment positions, excluding the C-terminal affinity tag. Predicted residue-residue contact probabilities were obtained from the AlphaFold Server output and used to assess the contribution of individual VHH18 residues to the predicted interface (Figure S10).

### Model building and refinement

AlphaFold 3-predicted models were used as starting models for model building. The models were rigid-body fitted into the cryo-EM density using UCSF ChimeraX.^42^ Models were subsequently rebuilt in Coot^43^ and refined interactively using ISOLDE.^44^ CV-B3 2C residues G321-Q329 were modelled into density adjacent to the VHH18 paratope. No interpretable density was observed for the remainder of 2C.

The full-complex model was refined using phenix.real_space_refine^45^, with secondary-structure, Ramachandran, and reference-model restraints. Atomic B factors were subsequently refined against the final 3.75 Å reconstruction with coordinates fixed, together with a group occupancy for the 2C peptide. Refinements initiated from different peptide occupancies yielded comparable map-model correlations, consistent with partial occupancy of the peptide. The Fab-only model was independently refined against the 3.80 Å Fab reconstruction using phenix.real_space_refine.

### Model validation

Atomic models were validated using phenix.validation_cryoem and MolProbity in Phenix 1.21.1^46^, with geometric statistics calculated using the conformation-dependent library^47^ (Table S2). Agreement between the models and sharpened cryo-EM maps was assessed by model-to-map Fourier shell correlation (FSC) within the corresponding solvent masks, yielding resolutions of 3.97 Å and 3.93 Å for the ternary complex and Fab-only models, respectively, at the FSC = 0.5 criterion. Gold-standard half-map FSC curves, model-to-map FSC curves, and local-resolution distributions were calculated from the deposited maps, half maps, and masks using custom Python scripts (NumPy and Matplotlib).

### Structural analysis and visualization

Multiple sequence alignments were generated using Clustal Omega^48^ and visualized with ESPript 3.2.^49^ VHH18 residues are numbered sequentially from the N terminus after cleavage of the signal peptide (pelB); complementarity-determining regions (CDRs) were assigned according to the IMGT scheme.^50^ Protein-protein interfaces were analyzed using PDBePISA^51^ and UCSF ChimeraX 1.11.1.^42^ VHH18 paratope residues were defined as residues with at least one non-hydrogen atom within 4.0 Å of a non-hydrogen atom of the 2C peptide. Hydrogen bonds were identified using the ChimeraX hbonds command with relaxed distance and angular criteria (0.4 Å and 20°, respectively). The cryo-EM-derived and AlphaFold 3-predicted legoVHH18-peptide models were compared following superposition of VHH18 using the ChimeraX Matchmaker tool.

Structural figures were prepared in UCSF ChimeraX. Local resolution estimates were mapped onto locally filtered cryo-EM maps, and representative density surrounding the fitted atomic models was displayed using the sharpened maps. Structural biology software used in this study was maintained and distributed through SBGrid.^52^

### Statistical analysis

Statistical analyses were performed using GraphPad Prism software (v10). Graphs were prepared using GraphPad Prism or custom Python scripts (NumPy and Matplotlib), as appropriate. All functional experiments were performed in at least technical duplicates and repeated at least twice on different days, and similar results were obtained. No statistical method was used to predetermine sample size. No data were excluded from the biochemical analyses.

## DATA AVAILABILITY

The atomic coordinates and cryo-EM maps of the 8D3 Fab fragment have been deposited in the Protein Data Bank (PDB) and Electron Microscopy Data Bank (EMDB) under accession codes 50ZV and EMD-100984, respectively. The corresponding accession codes for the ternary complex are PDB 50ZT and EMD-100983. The deposited EM data include the final unsharpened, sharpened and local-resolution-filtered maps, half-maps and masks. Plasmids of the original VHH constructs are available on EVA (https://www.european-virus-archive.com/). Plasmids of the hex-2C toolbox and the VHH-Fc constructs will be deposited to Addgene and referenced here before final publication. All other reagents and relevant data are available from the authors upon reasonable request.

## SUPPORTING INFORMATION

Figures S1-S13: Additional experiments

Table S1: Amino acid sequences of selected constructs used in this work.

Table S2: Cryo-EM data collection, refinement and validation statistics

## ACKNOWLEDGEMENTS

D.L.H. acknowledges support from the Dutch Research Council (NWO) through a Veni grant (VI.Veni.212.102), the European Research Council (ERC) under the Horizon Europe program (ERC-2024-STG, PicAAA; grant agreement No. 101164550), and the Beijerinck Premium of the M.W. Beijerinck Virology Fund, awarded by the Royal Netherlands Academy of Arts and Sciences (KNAW). J.S. acknowledges support from the Dutch Research Council (NWO) through the Gravitation program (Institute for Chemical Immunology [ICI]; grant 024.002.009) and the European Research Council (ERC) under the Horizon Europe program (FLAVIR; grant agreement No. 101077640).

V.P.M. was supported by a Fellowship for Postgraduate Studies Abroad from the “la Caixa” Foundation (fellowship ID: LCF/BQ/EU21/11890070). We thank Robert Creutznacher for assistance with protein purification, Coco Niemel for cloning of VHH-Fc constructs, and the members of the Utrecht Virology Lab for valuable discussions and feedback throughout the project and during manuscript preparation. ChatGPT (OpenAI) and Claude (Anthropic) were used to assist with language editing and improve manuscript clarity and readability. Claude Code (Anthropic) was additionally used to assist in developing and troubleshooting custom UCSF ChimeraX and Python (NumPy/Matplotlib) scripts for structural visualization and figure preparation. All scripts were reviewed, executed, and validated by the authors using the original experimental data and structural models. The authors take full responsibility for the accuracy of the figures, scientific interpretations, and conclusions presented in this work.

## ABBREVIATIONS USED

CDR: complementarity-determining region HBD: helical bundle domain
HDX-MS: hydrogen-deuterium exchange mass spectrometry NTD: N-terminal domain
SEC: size exclusion chromatography
VHH: variable domain of a heavy-chain-only antibody, also referred to as a nanobody

## AUTHOR CONTRIBUTIONS

D.L.H. conceptualized the project. M.H., B.C., J.S., and D.L.H. coordinated the experimental work. M.H., C.E.K., B.C., J.S., and D.L.H. designed the experiments. M.H., V.P.M., D.L.H., B.C., and S.A.-M. designed the protein constructs. M.H., V.P.M., T.D., S.A.-M., and M.C. cloned the protein constructs and performed protein production and purification. V.P.M. performed ELISA experiments. M.H., V.P.M., and T.D. conducted ATPase assays. M.H. and V.P.M. performed size-exclusion chromatography experiments. C.E.K. performed hydrogen–deuterium exchange mass spectrometry (HDX-MS) and mass photometry experiments. C.E.K. and J.S. analyzed the HDX-MS and mass photometry data. D.L.H. performed AlphaFold 3 structure predictions. I.D. prepared cryo-EM samples and collected the data. D.L.H. processed the cryo-EM data and built and refined the atomic models. M.H. and D.L.H. analyzed the structural data. M.H. and D.L.H. curated the data. M.H., C.E.K., and D.L.H. visualized the data. B.C., J.S., and D.L.H. acquired funding. F.J.M.vK., B.C., J.S., and D.L.H. provided resources, including equipment and reagents. F.J.M.vK., B.C., J.S., and D.L.H. supervised the project. M.H., C.E.K., V.P.M., and D.L.H. wrote the initial draft of the manuscript. All authors contributed to reviewing and editing subsequent versions.

