## Supplementary information for "Nanobodies reveal distinct inhibitory sites on the enterovirus 2C ATPase"

Correspondence to: j.snijder@uu.nl and d.l.hurdiss@uu.nl


**This PDF file includes:**

Figures S1 to S13

Tables S1 to S2

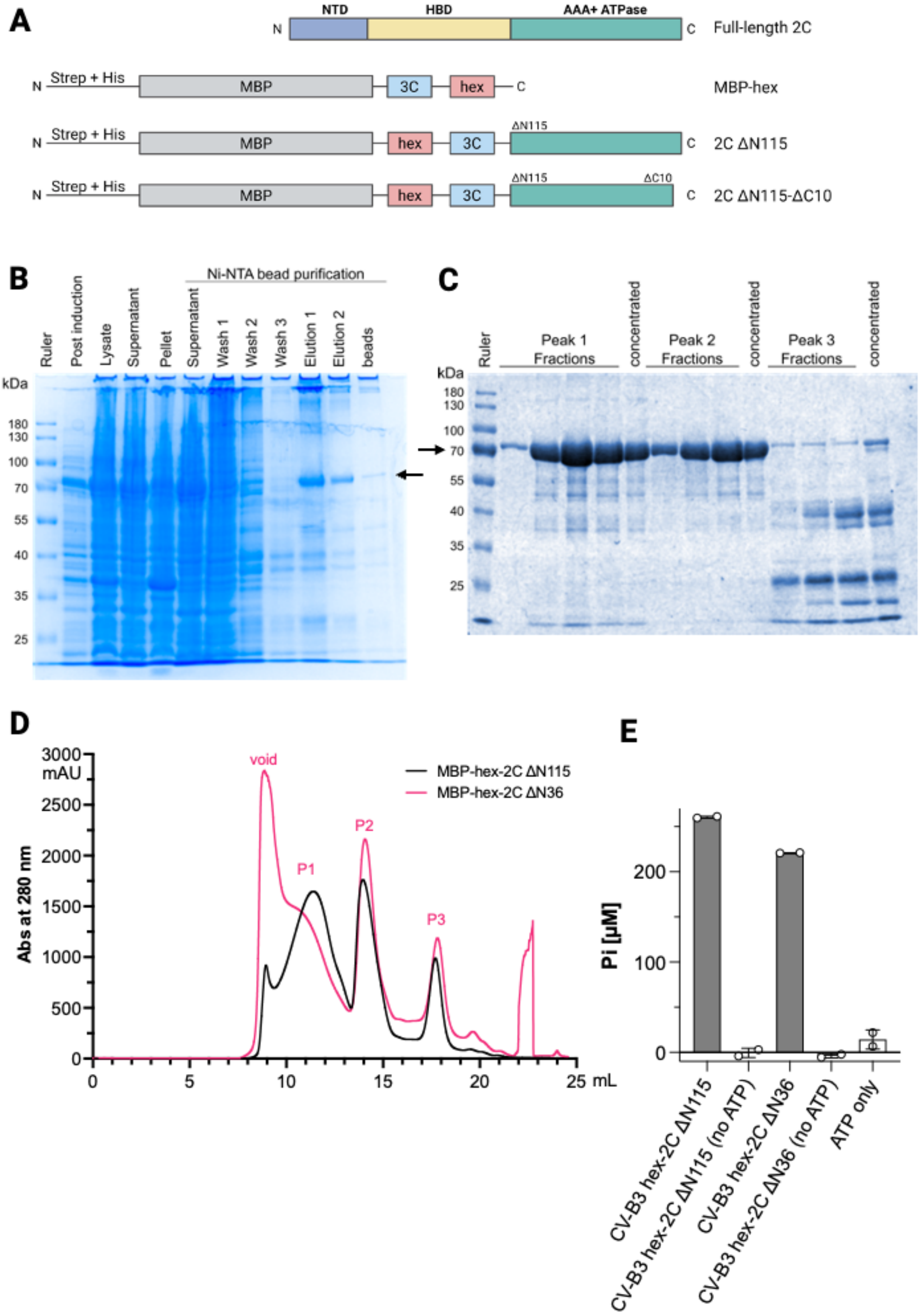


**Figure S1: Characterization of CV-B3 2C constructs.**

**(A)** Linear representation of all remaining CV-B3 2C constructs not yet shown in Fig 1A used in this study. Created in BioRender. **(B)** Expression and affinity tag purification via Ni-NTA beads of hex-2C ΔN36. Arrow indicates the construct of interest. **(C)** Fractions of the three peaks of the size-exclusion chromatogram (SEC) from (D). Peak 2 was used for further analyses. Arrow indicates the construct of interest. **(D)** SEC profile comparing hex-2C ΔN115 (in black) to ΔN36 (in pink). **(E)** ATPase assays confirm comparable 2C-specific activity for both constructs, hex-2C ΔN115 and ΔN36.

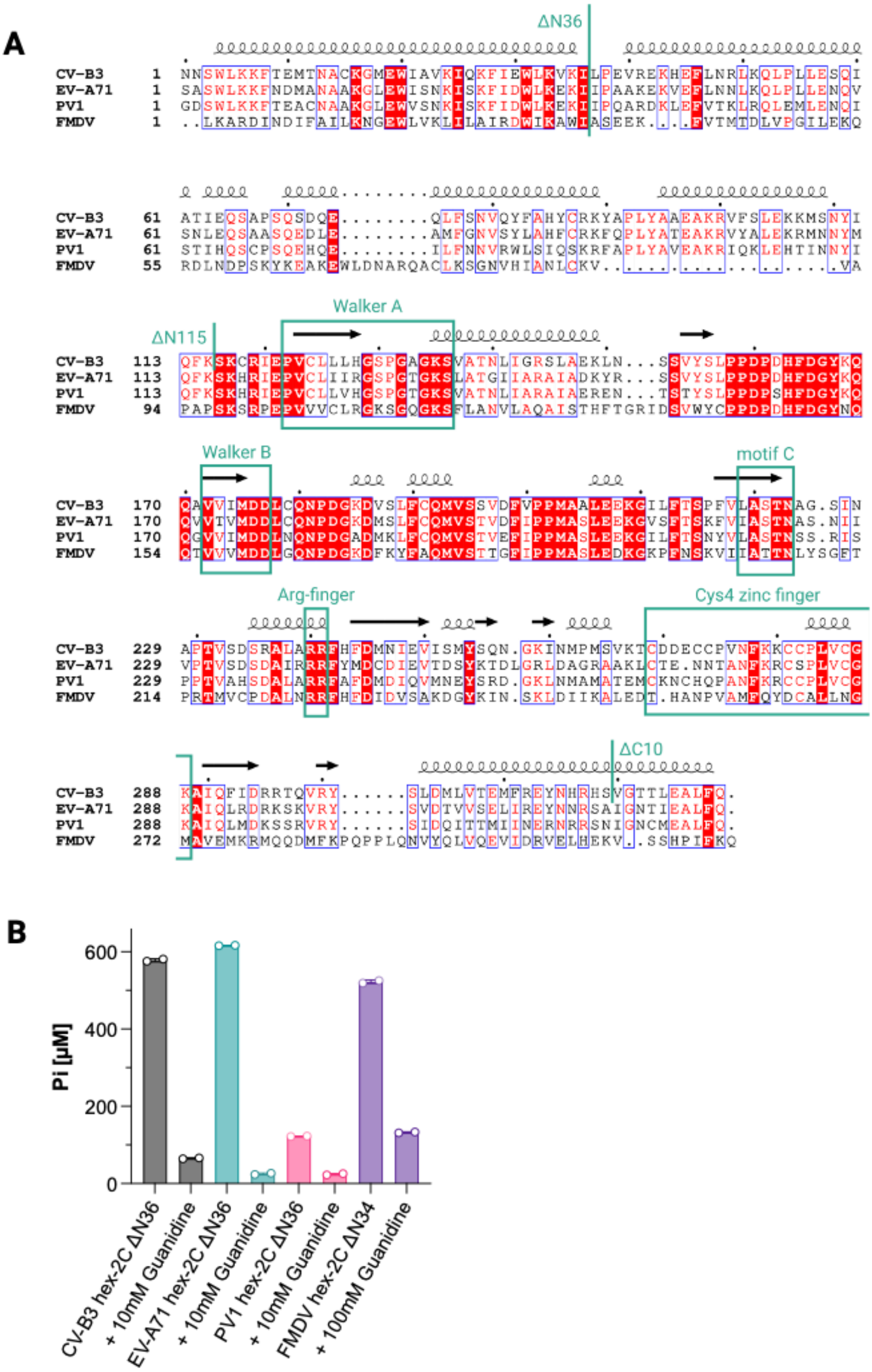


**Figure S2: Characterization of 2C across different species.**

**(A)** Sequence alignment of 2Cs from CV-B3, EV-A71, PV1, and FMDV, using the ESPript 3.2 analysis tool to highlight sequence similarities, with the secondary structures of the AF3 prediction of CV-B3 2C depicted on top. The known motifs of 2C are indicated in teal boxes and the different truncations (ΔN36, ΔN115, and ΔC10) are marked. The ΔN36 equivalent truncation of FMDV corresponds to ΔN34. **(B)** ATPase assay confirms 2C activity for the hex2C-constructs of CV-B3, EV-A71, PV1, and FMDV, and their inhibition by Guanidine.

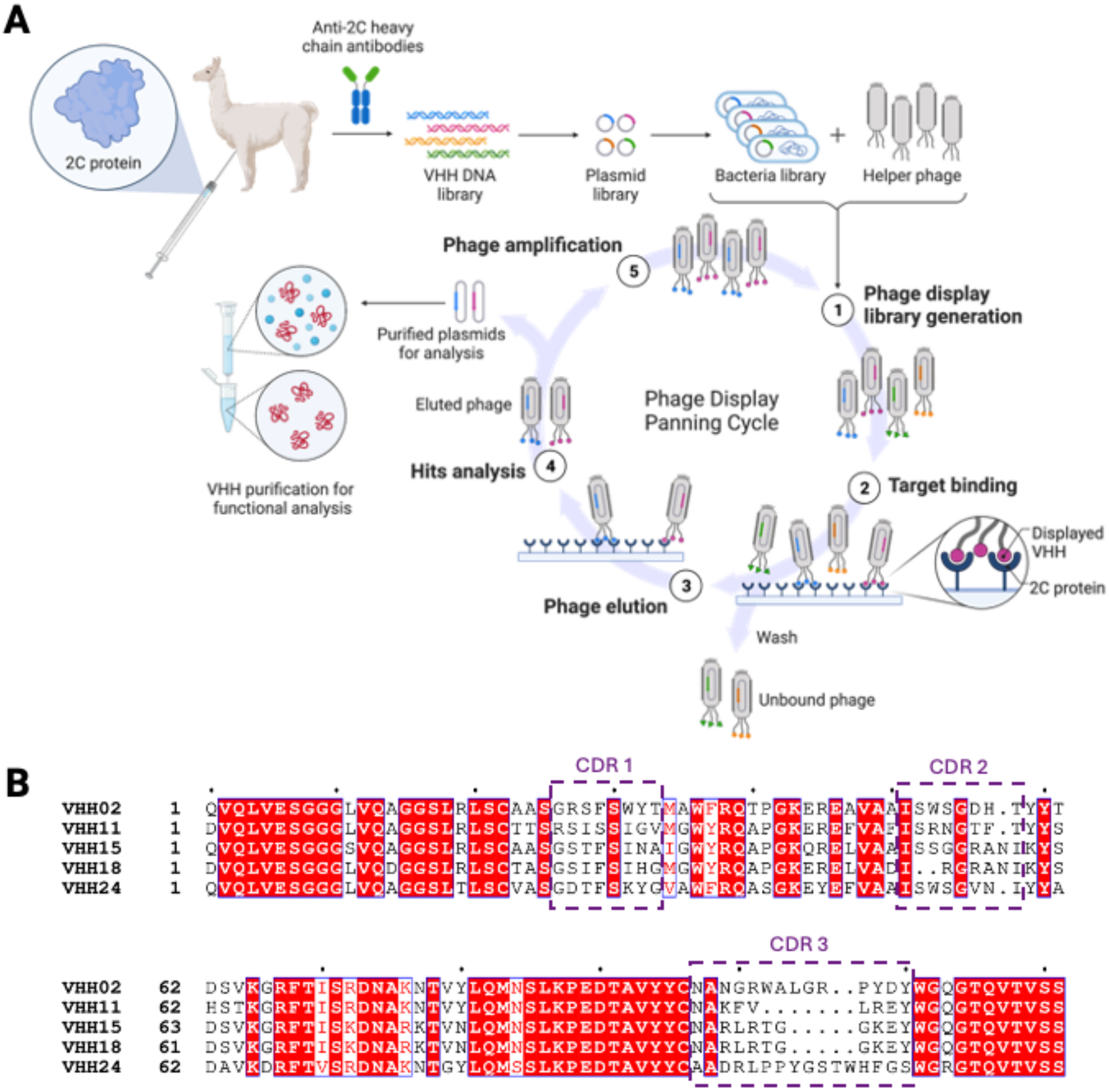


**Figure S3: Nanobodies against CV-B3 2C.**

**(A)** Provenance of the initial VHH constructs provided by collaborators at Aix-Marseille Université: llama immunization, library generation and screening to obtain CV-B3 2C-specific candidates. Created in BioRender. **(B)** Sequence alignment of the five VHHs. The three CDR loops according to the IMGT convention are indicated.

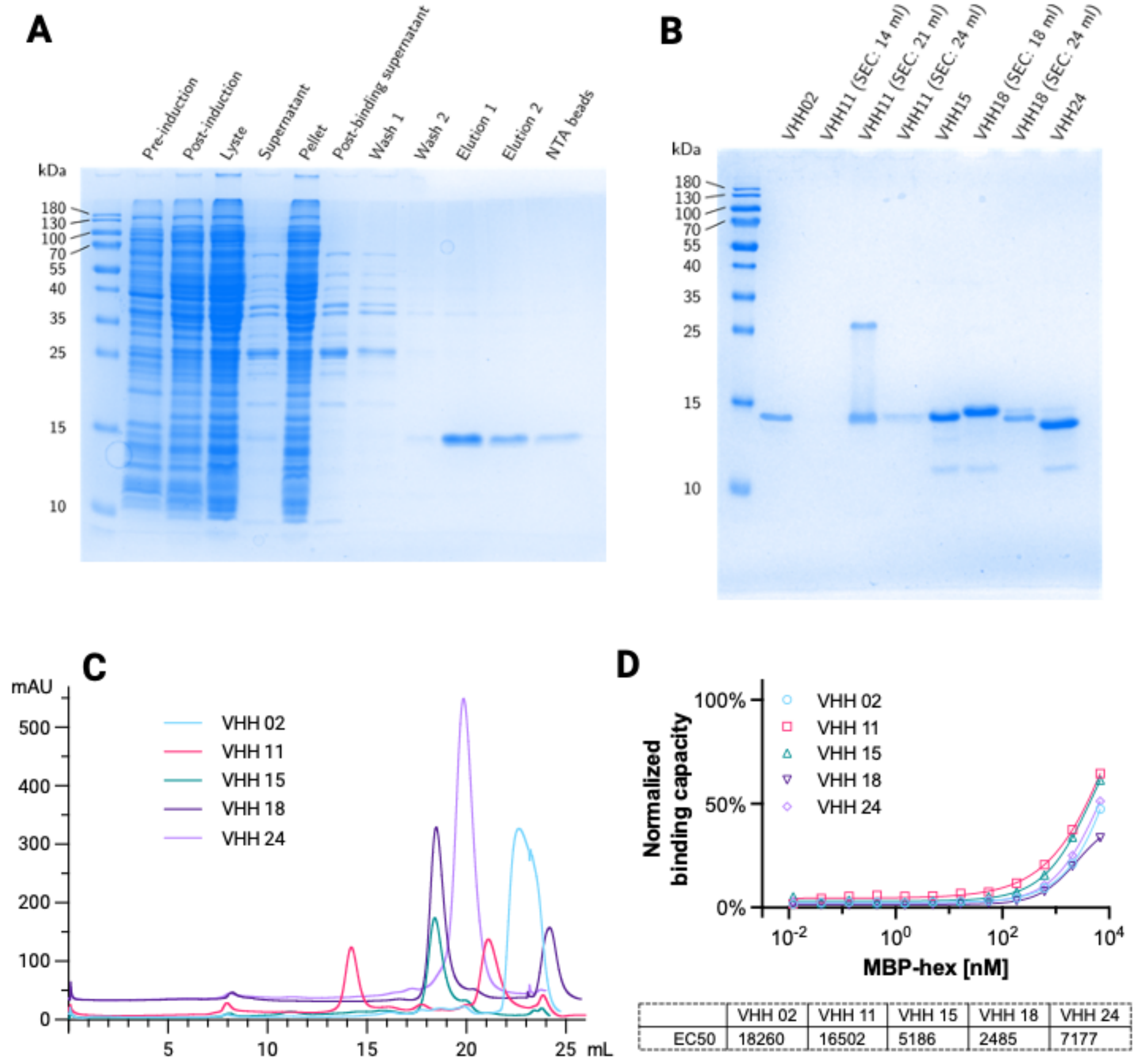


| | VHH 02 | VHH 11 | VHH 15 | VHH 18 | VHH 24 |
| --- | --- | --- | --- | --- | --- |
| EC50 | 18260 | 16502 | 5186 | 2485 | 7177 |

**Figure S4: Purification and additional characterization of nanobodies.**

**(A)** The SDS-PAGE shows the individual steps of VHH18 from expression to purification via Ni-NTA beads. **(B)** All five purified nanobodies after size-exclusion chromatography. For VHH11 the peak at around 21 mL was used, while for VHH18 the first peak at around 18 mL. **(C)** SEC profile of all five nanobodies in comparison. **(D)** ELISA of all 5 nanobodies against the control protein, MBP-hex, shows background binding only at high concentrations. The data show a representative result in technical duplicates for each concentration. EC50 values are in nM.

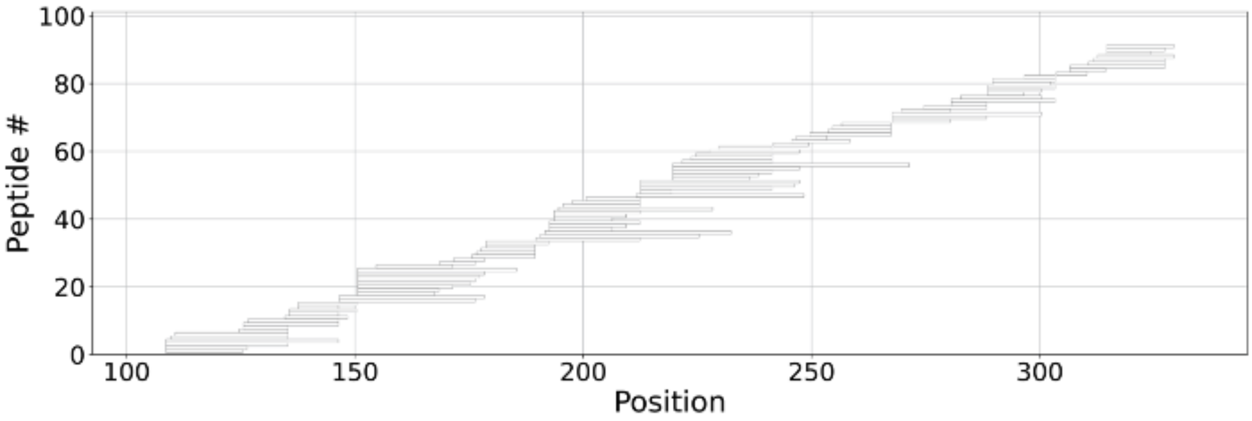


**Figure S5:** Coverage map of 2C ΔN115 for HDX-MS analysis. Coverage map shows 91 peptides with a 100% sequence coverage and a redundancy of 7.63.

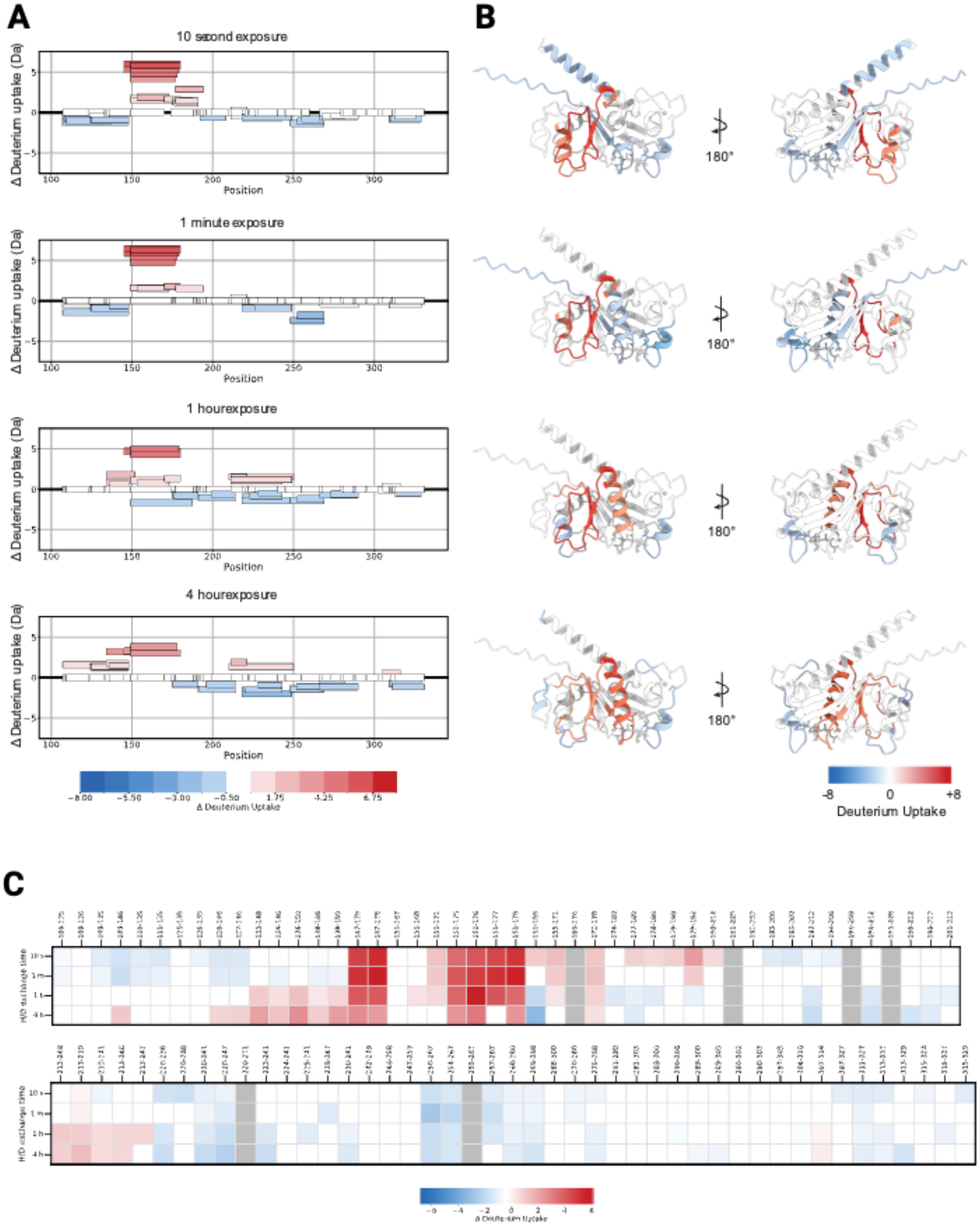


**Figure S6: Details of the HDX-MS analysis of CV-B3 2C ΔN115 upon binding of VHH24.**

**(A)** Woods plots for binding of VHH24 to 2C. Each bar represents a peptide along the sequence of CV-B3 2C ΔN115. **(B)** Projection of uptake data onto AF3 prediction of 2C including an ATP molecule with a Mg and Zn ion. Coloring scripts were made using the mean uptake for each residue. **(C)** Heatmap showing uptake per timepoint, per peptide for 2C. Peptides shown in grey were not found in the nanobody-bound state. The 2C construct contained seven additional amino acids N-terminally due to cleavage and a short linker region, thus starting at 109 instead of 116.

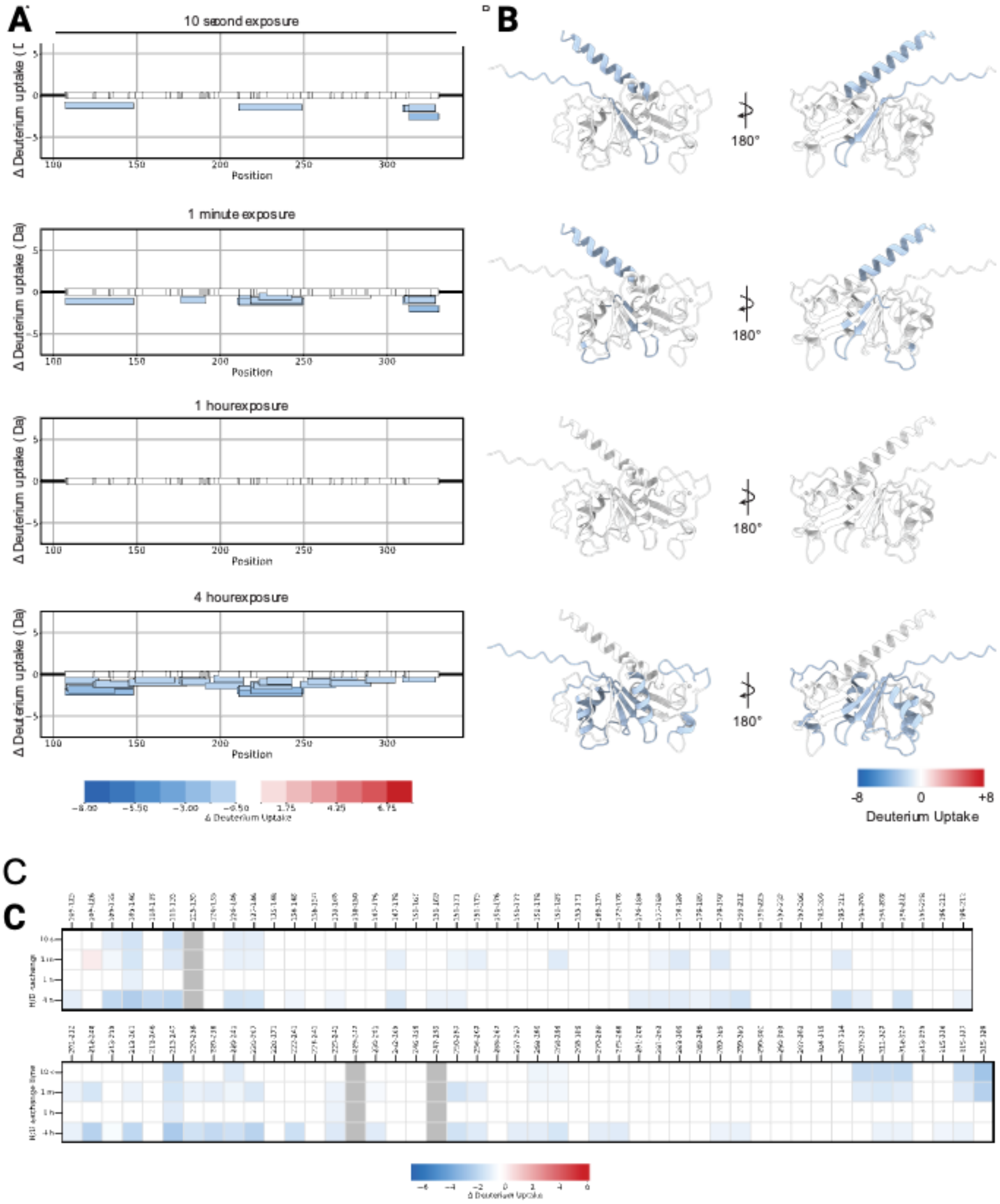


**Figure S7: Details of the HDX-MS analysis of CV-B3 2C ΔN115 upon incubation with VHH18.** **(A)** Woods plots for binding of VHH18 to 2C. Each bar represents a peptide along the sequence of CV-B3 2C ΔN115. **(B)** Projection of uptake data onto AF3 prediction of 2C including an ATP molecule with a Mg and Zn ion. Coloring scripts were made using the mean uptake for each residue. **(C)** Heatmap showing uptake per timepoint, per peptide for 2C. Peptides shown in grey were not found in the nanobody-bound state. The 2C construct contained seven additional amino acids N-terminally due to cleavage and a short linker region, thus starting at 109 instead of 116.

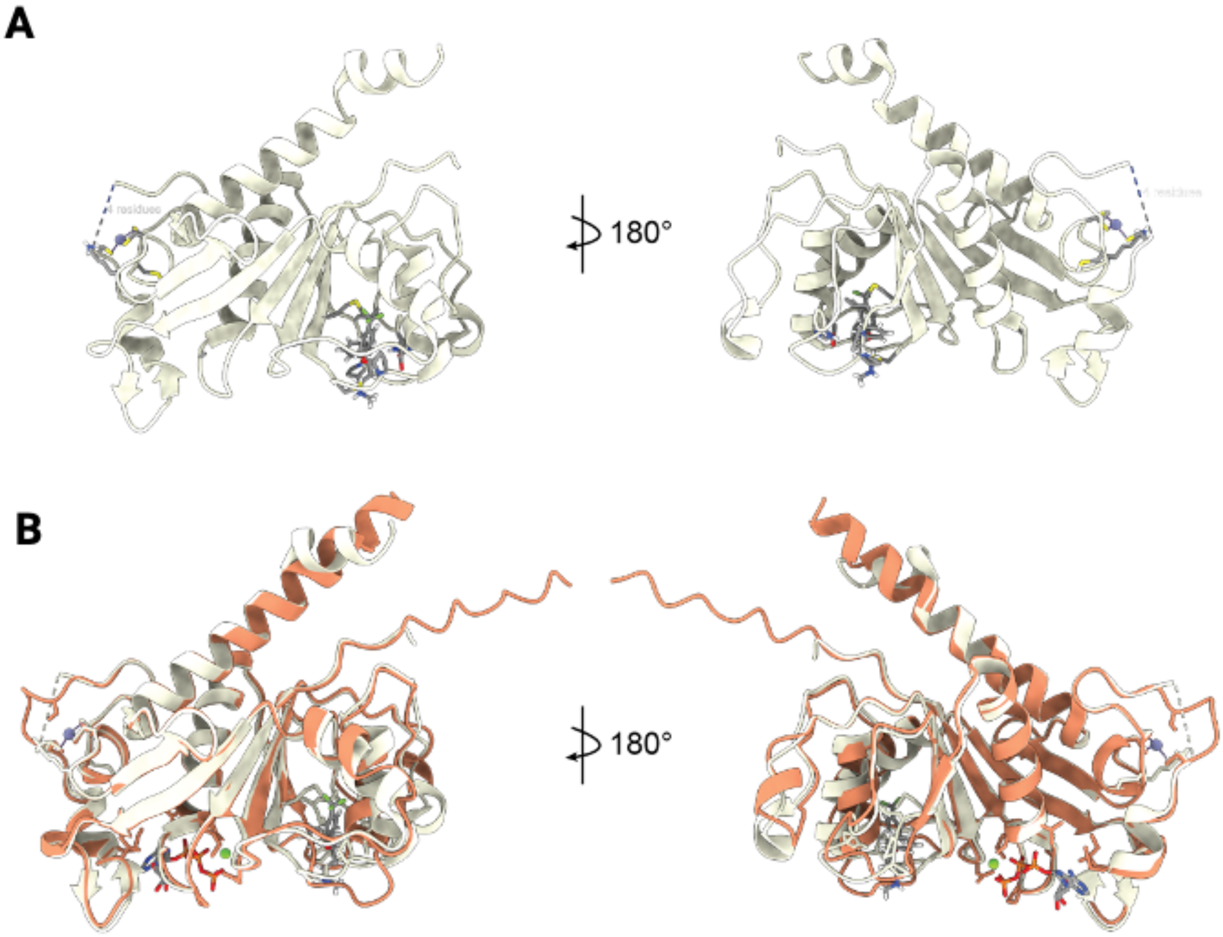


**Figure S8: Comparison between the crystal structure of 2C and the AF3 prediction.**

**(A)** Crystal structure of 2C (in white-grey, PDB: 6T3W, ref Hurdiss 2022) including the Zn ion (lavender), the zinc-ion complexing cysteines as sticks, and the inhibitory drug SFX. **(B)** Overlay of the 2C crystal structure from A (in white-grey) with the AF3 model of 2C (in orange) with the predicted ATP molecule in stick form, the magnesium ion (in green), and the zinc-coordinating cysteines as sticks in both structures; RMSD of 0.693 Å between 174 pruned atom pairs.

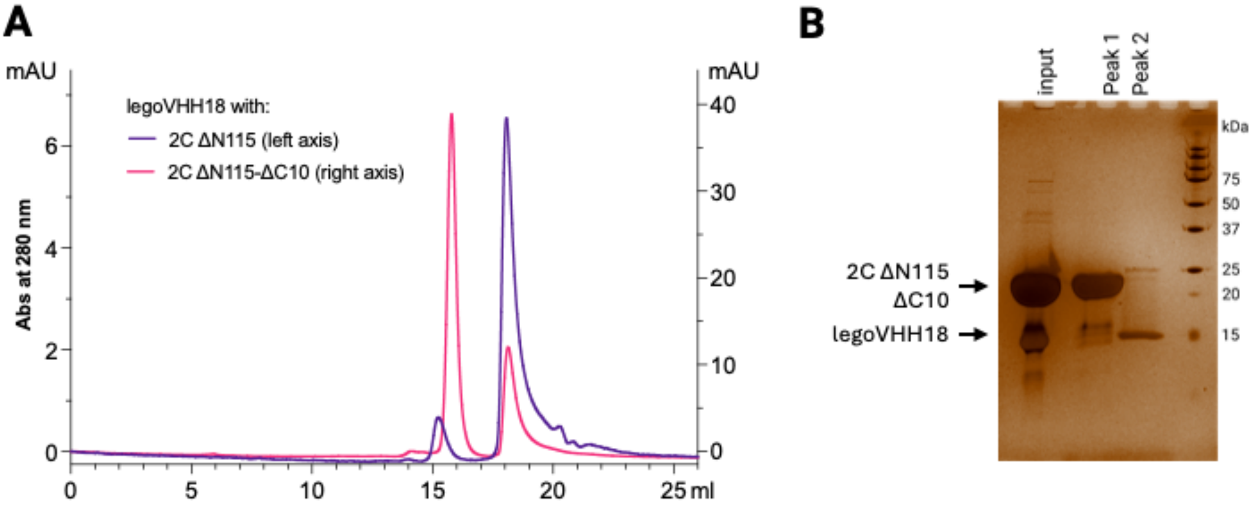


**Figure S9: Truncation of the 2C C-terminus confirms the VHH18 epitope.**

**(A)** SEC analysis of 2C ΔN115 with legoVHH18 (lilac curve) indicates formation of a complex in the first peak (Figure S11B,C). After truncation of the last ten amino acids of 2C (2C ΔN115-ΔC10) and after incubation with legoVHH18, SEC analysis shows a shift to a lower hydrodynamic radius in the first peak (pink curve), indicative of a loss of complex formation. **(B)** SDS-PAGE analysis of the two peaks from the SEC run of 2C ΔN115-ΔC10 with legoVHH18 from (A) (pink curve) confirms that no complex was formed and that the two proteins eluted in separate peaks.

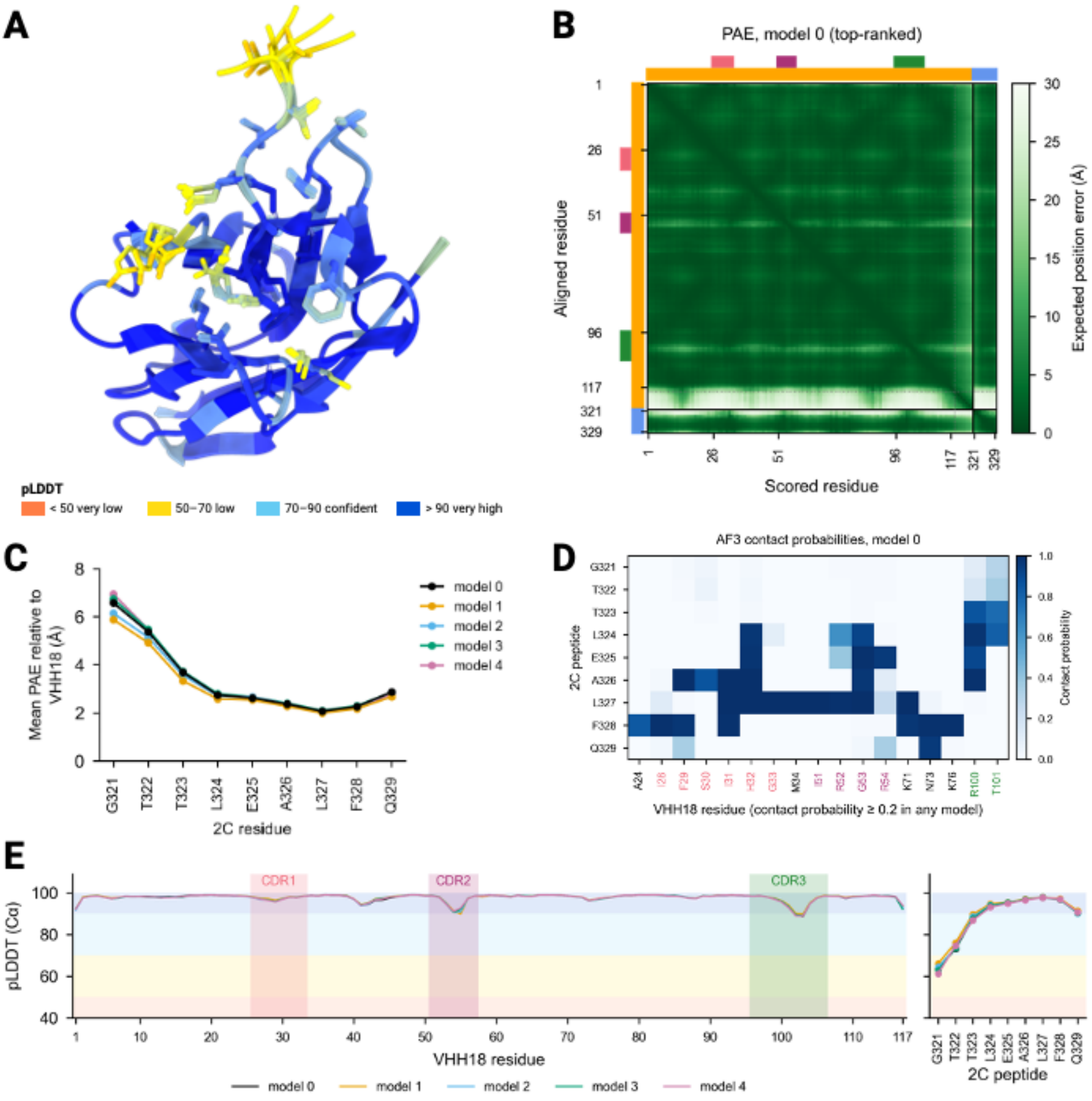



**F**

| Model | Ranking score | pTM | ipTM | ipTM VHH18–2C | Min. interface PAE (Å) | Mean PAE 2C vs VHH18 (Å) | Peptide pLDDT | Clash |
|---|---|---|---|---|---|---|---|---|
| 0 (top-ranked) | 0.89 | 0.88 | 0.82 | 0.82 | 0.84 | 3.4 | 88.3 | no |
| 1 | 0.89 | 0.89 | 0.84 | 0.84 | 0.84 | 3.2 | 89.5 | no |
| 2 | 0.88 | 0.88 | 0.83 | 0.83 | 0.84 | 3.3 | 88.6 | no |
| 3 | 0.87 | 0.88 | 0.82 | 0.82 | 0.84 | 3.4 | 88.3 | no |
| 4 | 0.87 | 0.89 | 0.82 | 0.82 | 0.84 | 3.4 | 88.1 | no |

**Figure S10: AlphaFold 3 prediction of legoVHH18 bound to the 2C C-terminal peptide.**

**(A)** Five AlphaFold 3 models of legoVHH18 with 2C residues 321–329, superposed on VHH18 and coloured by pLDDT. **(B)** Predicted aligned error (PAE) of the top-ranked model; bars mark VHH18 (orange), the 2C peptide (blue) and CDR1–3 (IMGT definitions); the dotted line marks the C-terminal His tag. **(C)** Mean PAE of each 2C residue when the models are aligned on VHH18 (VHH18 residues 1–117; the LEHHHHHH tag is excluded), for all five models. Lower values indicate a more confidently placed residue. **(D)** AlphaFold 3 contact probabilities between the peptide and VHH18 residues (residues with probability $\geq 0.2$ in any model; CDR residues coloured). **(E)** Per-residue $C\alpha$ pLDDT of VHH18 (CDRs, defined according to IMGT, shaded) and the 2C peptide for all five models. **(F)** Confidence metrics of the five models.

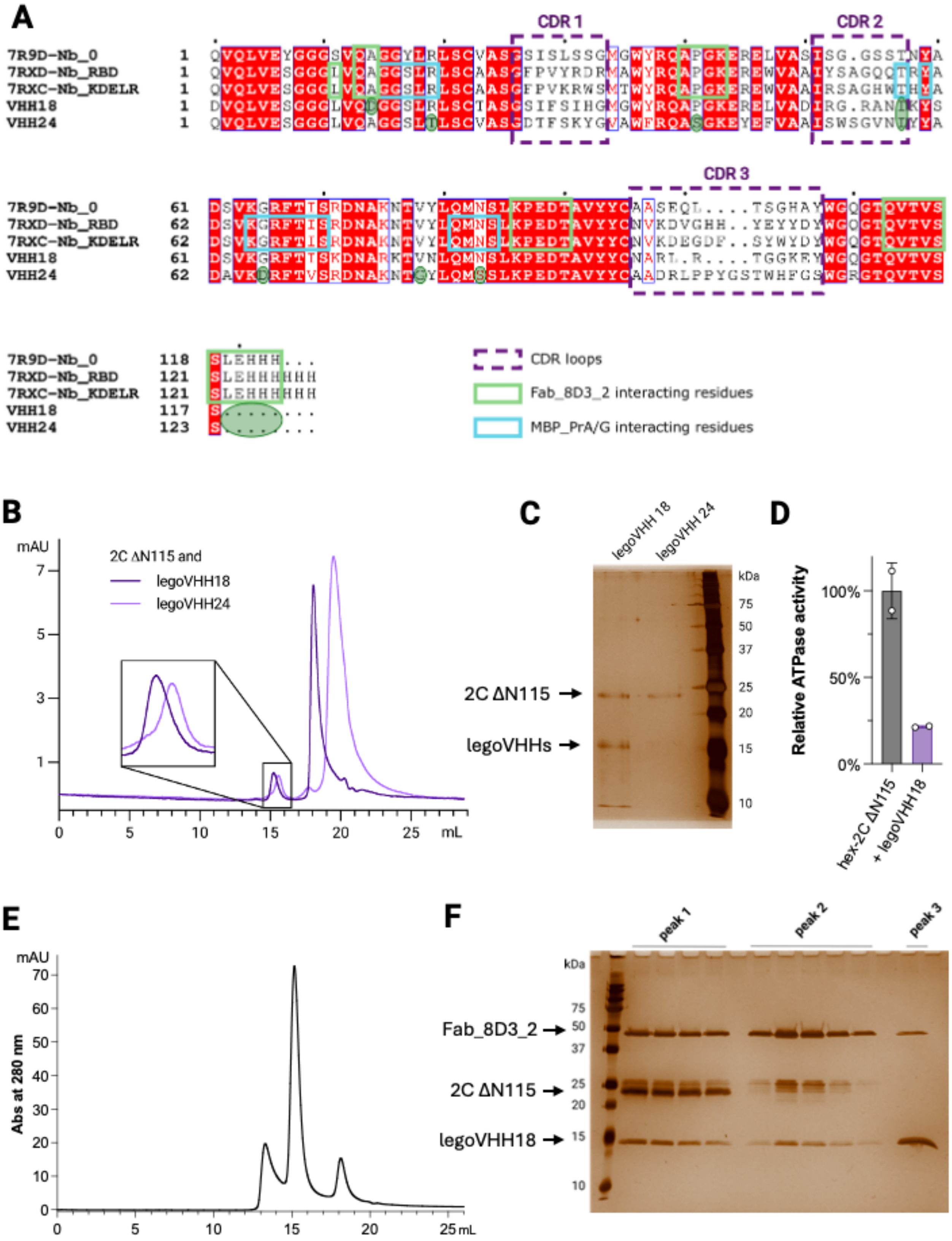

A
CDR 1
CDR 2
7R9D-Nb_0 1 QVQLVEYGGGSVQAGGYLRLSCVASGSISLSSGMGWYRQAPGKERELVASISG.GSSTNYA
7RXD-Nb_RBD 1 QVQLVESGGGLVQAGGSLRLSCAASGFPVYRDRMAWYRQAPGKEREWVAAIYSAGQQTRYA
7RXC-Nb_KDELR 1 QVQLVESGGGLVQAGGSLRLSCAASGFPVKRWSMTWYRQAPGKEREWVAAIRSAGHWTHYA
VHH18 1 DVQLVESGGGLVQDGGSLRLSCTASGSIFSIHGMGWYRQAPGKERELVADIRG.RANIKYS
VHH24 1 QVQLVESGGGLVQAGGSLTLSCVASGDTFSKYGVAWFRQASGKEYEFVAAISWSGVNIYYA
CDR 3
7R9D-Nb_0 61 DSVKGRFTISRDNAKNTVYLQMNSLKPEDTAVYYCAASEQL....TSGHAYWGQGTQVTVS
7RXD-Nb_RBD 62 DSVKGRFTISRDNAKNTVYLQMNSLKPEDTAVYYCNVKDVGHH..YEYYDYWGQGTQVTVS
7RXC-Nb_KDELR 62 DSVKGRFTISRDNAKNTVYLQMNSLKPEDTAVYYCNVKDEGDF..SYWYDYWGQGTQVTVS
VHH18 61 DSVKGRFTISKDNARKTVNLQMNSLKPEDTAVYYCNARL.R....TGGKEYWGQGTQVTVS
VHH24 62 DAVKDRFTVSRDNAKNTGYLQMSSLKPEDTAVYYCAADRLPPYGSTWHFGSWGRGTQVTVS
7R9D-Nb_0 118 SLEHHH...
7RXD-Nb_RBD 121 SLEHHHHHH
7RXC-Nb_KDELR 121 SLEHHHHHH
VHH18 117 S........
VHH24 123 S........
CDR loops
Fab_8D3_2 interacting residues
MBP_PrA/G interacting residues
B
mAU
7
5
3
1
2C ΔN115 and
legoVHH18
legoVHH24
0 5 10 15 20 25 mL
C
legoVHH 18
legoVHH 24
kDa
75
50
37
25
20
15
10
2C ΔN115
legoVHHs
D
Relative ATPase activity
100%
50%
0%
hex-2C ΔN115
+ legoVHH18
E
mAU
Abs at 280 nm
70
60
50
40
30
20
10
0
0 5 10 15 20 25 mL
F
peak 1
peak 2
peak 3
kDa
75
50
37
25
20
15
10
Fab_8D3_2
2C ΔN115
legoVHH18

**Figure S11: Legonization of VHH18 and VHH24.**

**(A)** Sequence alignment of the previously published legobody nanobodies (Wu and Rapoport 2021) against our VHH18 and VHH24, to determine residues that needed to be adapted for the legobody scaffold. CDR loops according to the IMGT convention are marked in lilac with dashed lines. Residues of the top 3 sequences interacting with Fab_8D3_2 are marked in solid light green lines, and residues that interact with the MBP_PrA/G construct of sequence 2 and 3 are marked in solid, light blue boxes. The latter two needed to be adjusted to make our nanobodies amenable for the legobody scaffold (marked as green, filled ovals). **(B)** SEC profile of the legonized VHHs after incubation with CV-B3 2C ΔN115. Only legoVHH18 shows a shift to a higher hydrodynamic volume indicative of complex formation. **(C)** SDS-PAGE analysis of the zoomed in peak of (B) confirms a complex with 2C for the legoVHH18, but not for legoVHH24. **(D)** ATPase assays of legoVHH18 confirm successful inhibition after legonization. **(E)** SEC profile after incubation of the three constituents for the complex: 2C ΔN115, legoVHH18, and Fab_8D3_2. **(F)** SDS-PAGE analysis of the three peaks from (E). Peak 1 contained all three constituents and was used for cryo-EM grid preparation.

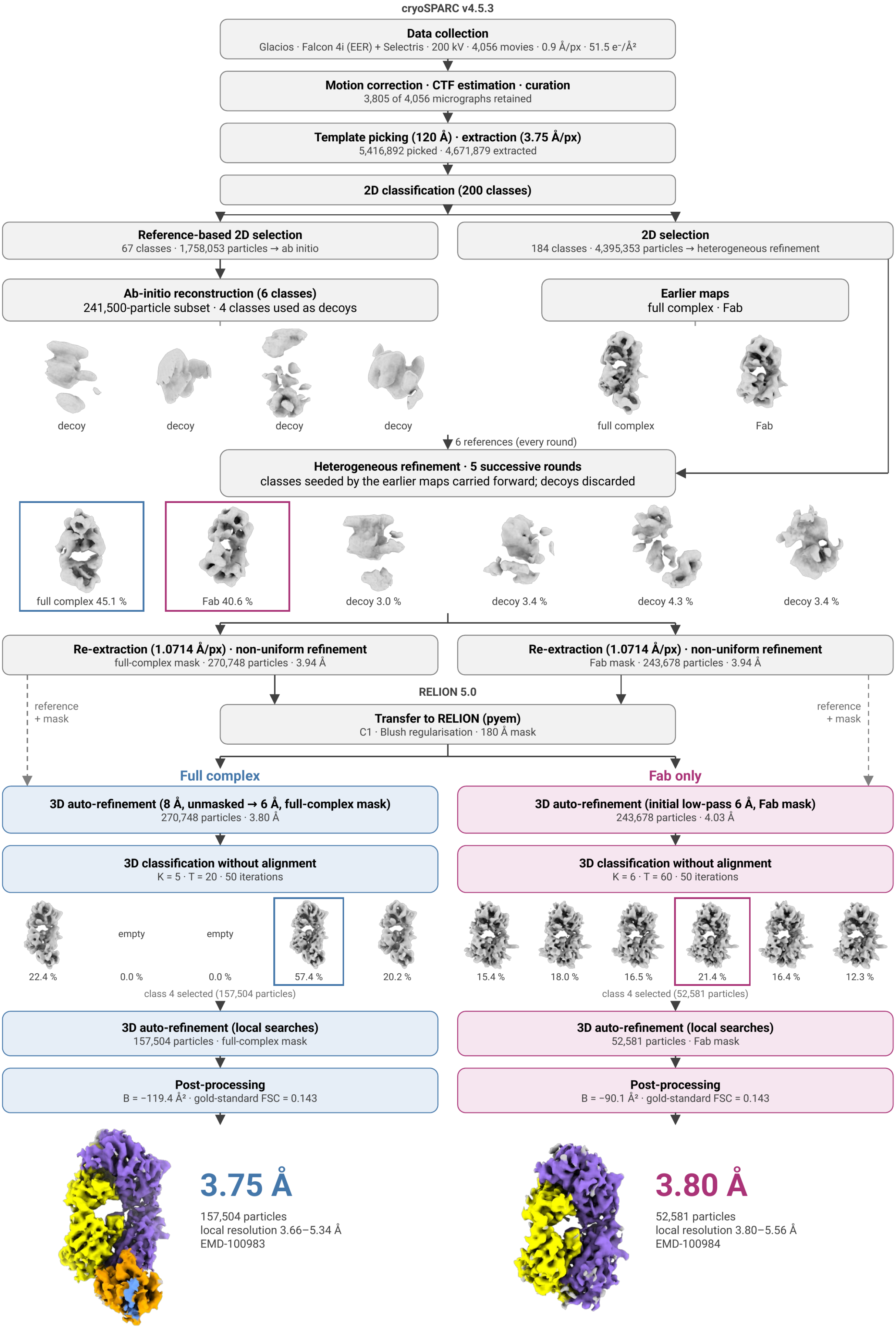


**Figure S12: Cryo-EM data-processing workflow for the full complex and the Fab-only reconstruction.**

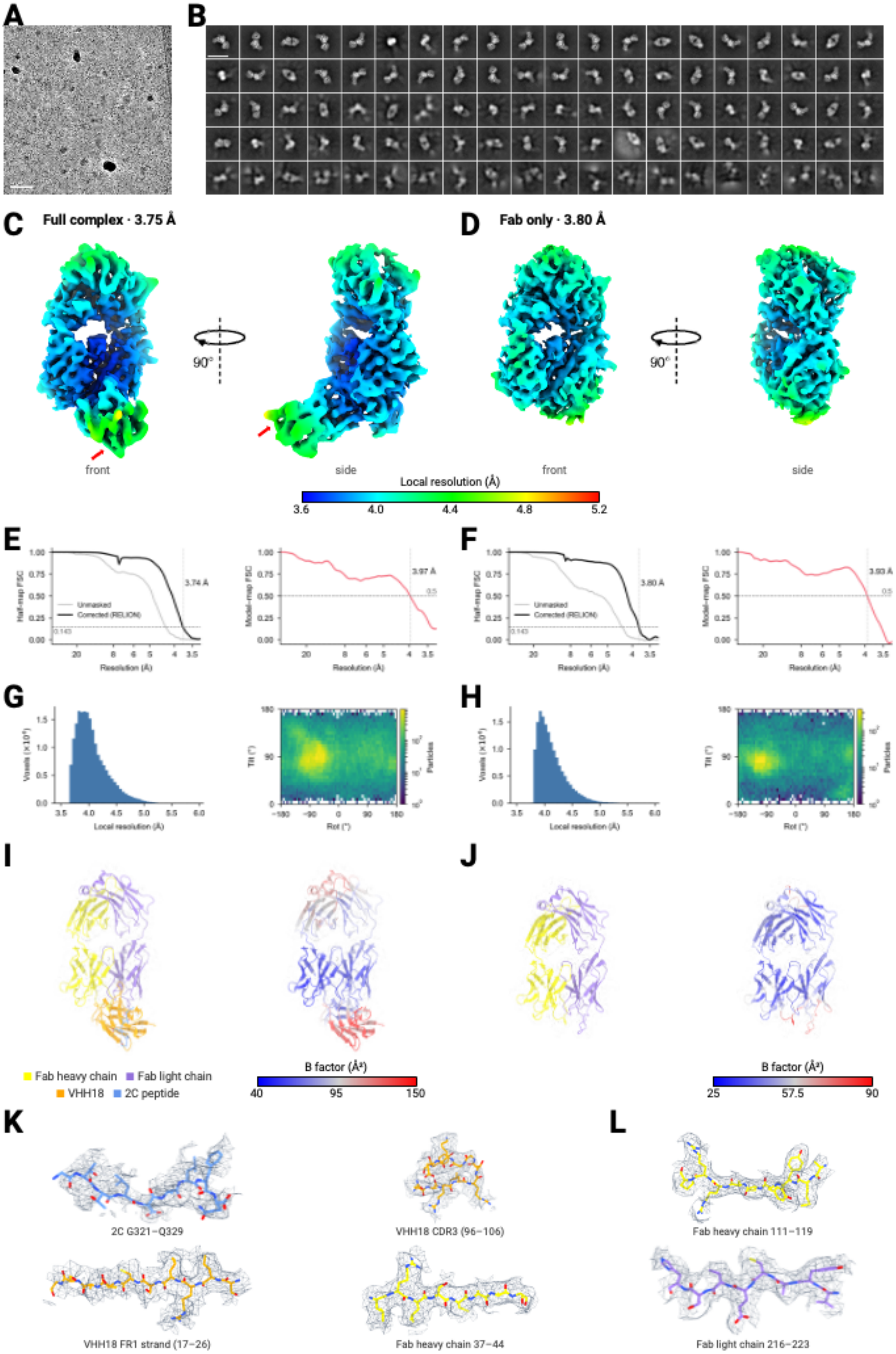

A
B
C
Full complex · 3.75 Å
90°
front
side
D
Fab only · 3.80 Å
90°
front
side
Local resolution (Å)
3.6 4.0 4.4 4.8 5.2
E
Half-map FSC
1.00 0.75 0.50 0.25 0.00
Unmasked
Corrected (RELION)
0.143
3.74 Å
20 8 6 5 4 3.5
Resolution (Å)
Model–map FSC
1.00 0.75 0.50 0.25 0.00
3.97 Å
0.5
20 8 6 5 4 3.5
Resolution (Å)
F
Half-map FSC
1.00 0.75 0.50 0.25 0.00
Unmasked
Corrected (RELION)
0.143
3.80 Å
20 8 6 5 4 3.5
Resolution (Å)
Model–map FSC
1.00 0.75 0.50 0.25 0.00
3.93 Å
0.5
20 8 6 5 4 3.5
Resolution (Å)
G
Voxels
1.5 1.0 0.5 0.0
3.5 4.0 4.5 5.0 5.5 6.0
Local resolution (Å)
Tilt (°)
180 90 0
−180 −90 0 90 180
Rot (°)
$10^2$ $10^1$ $10^0$
Particles
H
Voxels
1.5 1.0 0.5 0.0
3.5 4.0 4.5 5.0 5.5 6.0
Local resolution (Å)
Tilt (°)
180 90 0
−180 −90 0 90 180
Rot (°)
$10^2$ $10^1$ $10^0$
Particles
I
Fab heavy chain
Fab light chain
VHH18
2C peptide
B factor ($Å^2$)
40 95 150
J
B factor ($Å^2$)
25 57.5 90
K
2C G321–Q329
VHH18 CDR3 (96–106)
VHH18 FR1 strand (17–26)
Fab heavy chain 37–44
L
Fab heavy chain 111–119
Fab light chain 216–223

**Figure S13: Cryo-EM analysis of the VHH18–Fab–2C peptide complex and the Fab-only reconstruction.**

**(A)** Representative motion-corrected, dose-weighted micrograph from the single dataset used for both reconstructions (4× binned to 3.6 Å/px, Gaussian low-pass filtered, $\sigma$ = 7.2 Å). Scale bar, 50 nm. **(B)** All 100 class averages of a separate 2D classification (cryoSPARC) of 220,000 particles from the full-complex class of the final heterogeneous refinement, ordered by class size. Scale bar, 10 nm. **(C, D)** Locally filtered maps of the ternary complex (C) and the Fab-only reconstruction (D), contoured at 6$\sigma$ and coloured by local resolution (RELION). **(E, F)** Gold-standard half-map FSC curves (unmasked and corrected; resolution at FSC = 0.143) and model-versus-map FSC curves (masked; FSC = 0.5) for the ternary complex (E) and the Fab-only reconstruction (F). **(G, H)** Local-resolution distribution within the solvent mask, and angular distribution of particle orientations in the final RELION refinement. **(I, J)** Refined models in the sharpened maps coloured by chain (Fab heavy chain yellow, light chain medium purple, VHH18 orange, 2C peptide cornflower blue) and by atomic B factor. **(K, L)** Representative density (sharpened maps, 4.5$\sigma$, within 2.2 Å of the atoms shown). VHH18 residues are numbered sequentially (CDRs defined according to IMGT).

**Table S1: Amino acid sequences of selected constructs used in this work.**

Tags (His and Strep) and signal peptides are highlighted in yellow, MBP or the Fc-part are highlighted in grey, the 3C cleavage site is highlighted in blue, the cc-hex domain (Zaccai et al. 2011) is highlighted in green, the specific construct is highlighted in red.

| construct name | amino acid sequence |
| --- | --- |
| CV-B3<br>2C ΔN115<br>(Hurdiss et al. 2022) | MGSSHHHHHHMKIEEGKLVIWINGDKGYNGLAEVGKKFEKDTGIKVTVEHPDKLEEK<br>FPQVAATGDGPDIIFWAHDRFGGYAQSGLLAEITPDKAFQDKLYPFTWDAVRYNGKL<br>IAYPIAVEALSLIYNKDLLPNPPKTWEEIPALDKELKAKGKSALMFNLQEPYFTWPL<br>IAADGGYAFKYENGKYDIKDVGVDNAGAKAGLTFLVDLIKNKHMNADTDYSIAEAAF<br>NKGETAMTINGPWAWSNIDTSKVNYGVTVLPTFKGQPSKPFVGVLSAGINAASPNKE<br>LAKEFLENYLLTDEGLEAVNKDKPLGAVALKSYEEELAKDPRIAATMENAQKGEIMP<br>NIPQMSAFWYAVRTAVINAASGRQTVDEALKDAQTGGGGSGELKAIAQELKAIAKEL<br>KAIAWELKAIAQGAGGGGGSLEVLFQGPGGGGSSKCRIEPVCLLLHGSPGAGKSVAT<br>NLIGRSLAEKLNSSVYSLPPDPDHFDGYKQQAVVIMDDLCQNPDGKDVSLFCQMVSS<br>VDFVPPMAALEEKGILFTSPFVLASTNAGSINAPTVSDSRALARRFHFDMNIEVISM<br>YSQNGKINMPMSVKTCDDECCPVNFKKCCPLVCGKAIQFIDRRTQVRYSLDMLVTEM<br>FREYNHRHSVGTTLEALFQ* |
| CV-B3<br>2C ΔN115-ΔC10 | MGSSWSHPQFEKSAHHHHHHMKIEEGKLVIWINGDKGYNGLAEVGKKFEKDTGIKVT<br>VEHPDKLEEKFPQVAATGDGPDIIFWAHDRFGGYAQSGLLAEITPDKAFQDKLYPFT<br>WDAVRYNGKLIAYPIAVEALSLIYNKDLLPNPPKTWEEIPALDKELKAKGKSALMFN<br>LQEPYFTWPLIAADGGYAFKYENGKYDIKDVGVDNAGAKAGLTFLVDLIKNKHMNAD<br>TDYSIAEAAFNKGETAMTINGPWAWSNIDTSKVNYGVTVLPTFKGQPSKPFVGVLSA<br>GINAASPNKELAKEFLENYLLTDEGLEAVNKDKPLGAVALKSYEEELAKDPRIAATM<br>ENAQKGEIMPNIPQMSAFWYAVRTAVINAASGRQTVDEALKDAQTGGGGSLEVLFQG<br>PGGGGSLPEVREKHEFLNRLKQLPLLESQIATIEQSAPSQSDQEQLFSNVQYFAHYC<br>RKYAPLYAAEAKRVFSLEKKMSNYIQFKSKCRIEPVCLLLHGSPGAGKSVATNLIGR<br>SLAEKLNSSVYSLPPDPDHFDGYKQQAVVIMDDLCQNPDGKDVSLFCQMVSSVDFVP<br>PMAALEEKGILFTSPFVLASTNAGSINAPTVSDSRALARRFHFDMNIEVISMYSQNG<br>KINMPMSVKTCDDECCPVNFKKCCPLVCGKAIQFIDRRTQVRYSLDMLVTEMFREYN<br>HRHS* |
| CV-B3<br>hex-2C ΔN36 | MGSSWSHPQFEKSAHHHHHHMKIEEGKLVIWINGDKGYNGLAEVGKKFEKDTGIKVT<br>VEHPDKLEEKFPQVAATGDGPDIIFWAHDRFGGYAQSGLLAEITPDKAFQDKLYPFT<br>WDAVRYNGKLIAYPIAVEALSLIYNKDLLPNPPKTWEEIPALDKELKAKGKSALMFN<br>LQEPYFTWPLIAADGGYAFKYENGKYDIKDVGVDNAGAKAGLTFLVDLIKNKHMNAD<br>TDYSIAEAAFNKGETAMTINGPWAWSNIDTSKVNYGVTVLPTFKGQPSKPFVGVLSA<br>GINAASPNKELAKEFLENYLLTDEGLEAVNKDKPLGAVALKSYEEELAKDPRIAATM<br>ENAQKGEIMPNIPQMSAFWYAVRTAVINAASGRQTVDEALKDAQTGGGGSLEVLFQG<br>PGGGGSGGGGSGELKAIAQELKAIAKELKAIAWELKAIAQGAGGSGSYFQSNALPEV<br>REKHEFLNRLKQLPLLESQIATIEQSAPSQSDQEQLFSNVQYFAHYCRKYAPLYAAE<br>AKRVFSLEKKMSNYIQFKSKCRIEPVCLLLHGSPGAGKSVATNLIGRSLAEKLNSSV<br>YSLPPDPDHFDGYKQQAVVIMDDLCQNPDGKDVSLFCQMVSSVDFVPPMAALEEKGI<br>LFTSPFVLASTNAGSINAPTVSDSRALARRFHFDMNIEVISMYSQNGKINMPMSVKT<br>CDDECCPVNFKKCCPLVCGKAIQFIDRRTQVRYSLDMLVTEMFREYNHRHSVGTTLE<br>ALFQ* |

| construct name | amino acid sequence |
| --- | --- |
| CV-B3<br>hex-2C ΔN115<br>(Hurdiss et al. 2022) | MGSSWSHPQFEKSAHHHHHHMKIEEGKLVIWINGDKGYNGLAEVGKKFEKDTGIKVT<br>VEHPDKLEEKFPQVAATGDGPDIIFWAHDRFGGYAQSGLLAEITPDKAFQDKLYPFT<br>WDAVRYNGKLIAYPIAVEALSLIYNKDLLPNPPKTWEEIPALDKELKAKGKSALMFN<br>LQEPYFTWPLIAADGGYAFKYENGKYDIKDVGVDNAGAKAGLTFLVDLIKNKHMNAD<br>TDYSIAEAAFNKGETAMTINGPWAWSNIDTSKVNYGVTVLPTFKGQPSKPFVGVLSA<br>GINAASPNKELAKEFLENYLLTDEGLEAVNKDKPLGAVALKSYEEELAKDPRIAATM<br>ENAQKGEIMPNIPQMSAFWYAVRTAVINAASGRQTVDEALKDAQTGGGGSLEVLFQG<br>PGGGGSGGGGSGELKAIAQELKAIAKELKAIAWELKAIAQGAGGSGSYFQSNASKCR<br>IEPVCLLLHGSPGAGKSVATNLIGRSLAEKLNSSVYSLPPDPDHFDGYKQQAVVIMD<br>DLCQNPDGKDVSLFCQMVSSVDFVPPMAALEEKGILFTSPFVLASTNAGSINAPTVS<br>DSRALARRFHFDMNIEVISMYSQNGKINMPMSVKTCDDECCPVNFKKCCPLVCGKAI<br>QFIDRRTQVRYSLDMLVTEMFREYNHRHSVGTTLEALFQ* |
| EV-A71<br>hex-2C ΔN36 | MGSSWSHPQFEKSAHHHHHHMKIEEGKLVIWINGDKGYNGLAEVGKKFEKDTGIKVT<br>VEHPDKLEEKFPQVAATGDGPDIIFWAHDRFGGYAQSGLLAEITPDKAFQDKLYPFT<br>WDAVRYNGKLIAYPIAVEALSLIYNKDLLPNPPKTWEEIPALDKELKAKGKSALMFN<br>LQEPYFTWPLIAADGGYAFKYENGKYDIKDVGVDNAGAKAGLTFLVDLIKNKHMNAD<br>TDYSIAEAAFNKGETAMTINGPWAWSNIDTSKVNYGVTVLPTFKGQPSKPFVGVLSA<br>GINAASPNKELAKEFLENYLLTDEGLEAVNKDKPLGAVALKSYEEELAKDPRIAATM<br>ENAQKGEIMPNIPQMSAFWYAVRTAVINAASGRQTVDEALKDAQTGGGGSLEVLFQG<br>PGGGGSGGGGSGELKAIAQELKAIAKELKAIAWELKAIAQGAGGSGSYFQSNAIPAA<br>KEKVEFLNNLKQLPLLENQVSNLEQSAASQEDLEAMFGNVSYLAHFCRKFQPLYATE<br>AKRVYALEKRMNNYMQFKSKHRIEPVCLIIRGSPGTGKSLATGIIARAIADKYRSSV<br>YSLPPDPDHFDGYKQQVVTVMDDLCQNPDGKDMSLFCQMVSTVDFIPPMASLEEKGV<br>SFTSKFVIASTNASNIIVPTVSDSDAIRRRFYMDCDIEVTDSYKTDLGRLDAGRAAK<br>LCTENNTANFKRCSPLVCGKAIQLRDRKSKVRYSVDTVVSELIREYNNRSAIGNTIE<br>ALFQ* |
| PV1<br>hex-2C ΔN36 | MGSSWSHPQFEKSAHHHHHHMKIEEGKLVIWINGDKGYNGLAEVGKKFEKDTGIKVT<br>VEHPDKLEEKFPQVAATGDGPDIIFWAHDRFGGYAQSGLLAEITPDKAFQDKLYPFT<br>WDAVRYNGKLIAYPIAVEALSLIYNKDLLPNPPKTWEEIPALDKELKAKGKSALMFN<br>LQEPYFTWPLIAADGGYAFKYENGKYDIKDVGVDNAGAKAGLTFLVDLIKNKHMNAD<br>TDYSIAEAAFNKGETAMTINGPWAWSNIDTSKVNYGVTVLPTFKGQPSKPFVGVLSA<br>GINAASPNKELAKEFLENYLLTDEGLEAVNKDKPLGAVALKSYEEELAKDPRIAATM<br>ENAQKGEIMPNIPQMSAFWYAVRTAVINAASGRQTVDEALKDAQTGGGGSLEVLFQG<br>PGGGGSGGGGSGELKAIAQELKAIAKELKAIAWELKAIAQGAGGSGSYFQSNAIPQA<br>RDKLEFVTKLRQLEMLENQISTIHQSCPSQEHQEILFNNVRWLSIQSKRFAPLYAVE<br>AKRIQKLEHTINNYIQFKSKHRIEPVCLLVHGSPGTGKSVATNLIARAIAERENTST<br>YSLPPDPSHFDGYKQQGVVIMDDLNQNPDGADMKLFCQMVSTVEFIPPMASLEEKGI<br>LFTSNYVLASTNSSRISPPTVAHSDALARRFAFDMDIQVMNEYSRDGKLNMAMATEM<br>CKNCHQPANFKRCCPLVCGKAIQLMDKSSRVRYSIDQITTMIINERNRRSNIGNCME<br>ALFQ* |
| FMDV<br>hex-2C ΔN34 | MGSSWSHPQFEKSAHHHHHHMKIEEGKLVIWINGDKGYNGLAEVGKKFEKDTGIKVT<br>VEHPDKLEEKFPQVAATGDGPDIIFWAHDRFGGYAQSGLLAEITPDKAFQDKLYPFT<br>WDAVRYNGKLIAYPIAVEALSLIYNKDLLPNPPKTWEEIPALDKELKAKGKSALMFN<br>LQEPYFTWPLIAADGGYAFKYENGKYDIKDVGVDNAGAKAGLTFLVDLIKNKHMNAD<br>TDYSIAEAAFNKGETAMTINGPWAWSNIDTSKVNYGVTVLPTFKGQPSKPFVGVLSA<br>GINAASPNKELAKEFLENYLLTDEGLEAVNKDKPLGAVALKSYEEELAKDPRIAATM<br>ENAQKGEIMPNIPQMSAFWYAVRTAVINAASGRQTVDEALKDAQTGGGGSLEVLFQG<br>PGGGGSGGGGSGELKAIAQELKAIAKELKAIAWELKAIAQGAGGSGSYFQSNAASEE<br>KFVTMTDLVPGILEKQRDLNDPSKYKEAKEWLDNARQACLKSGNVHIANLCKVVAPA<br>PSKSRPEPVVVCLRGKSGQGKSFLANVLAQAISTHFTGRIDSVWYCPPDPDHFDGYN<br>QQTVVVMDDLGQNPDGKDFKYFAQMVSTTGFIPPMASLEDKGKPFNSKVIIATTNLY<br>SGFTPRTMVCPDALNRRFHFDIDVSAKDGYKINSKLDIIKALEDTHANPVAMFQYDC<br>ALLNGMAVEMKRMQQDMFKPQPPLQNVYQLVQEVIDRVELHEKVSSHPIFKQ* |

| construct name | amino acid sequence |
| --- | --- |
| MBP-hex (control) | MGSSWSHPQFEKSAHHHHHHMKIEEGKLVIWINGDKGYNGLAEVGKKFEKDTGIKVTVEHPDKLEEKFPQVAATGDGPDIIFWAHDRFGGYAQSGLLAEITPDKAFQDKLYPFTWDAVRYNGKLIAYPIAVEALSLIYNKDLLPNPPKTWEEIPALDKELKAKGKSALMFNLQEPYFTWPLIAADGGYAFKYENGKYDIKDVGVDNAGAKAGLTFLVDLIKNKHMNADTDYSIAEAAFNKGETAMTINGPWAWSNIDTSKVNYGVTVLPTFKGQPSKPFVGVLSAGINAASPNKELAKEFLENYLLTDEGLEAVNKDKPLGAVALKSYEEELAKDPRIAATMENAQKGEIMPNIPQMSAFWYAVRTAVINAASGRQTVDEALKDAQTGGGGSLEVLFQGPGGGGSGGGGSGELKAIAQELKAIAKELKAIAWELKAIAQGAGGSGSYFQSNA* |
| VHH02 | MKYLLPTAAAGLLLLAAQPAMAQVQLVESGGGLVQAGGSLRLSCAASGRSFSWYTMAWFRQTPGKEREAVAAISWSGDHTYYTDSVKGRFTISRDNAKNTVYLQMNSLKPEDTAVYYCNANGRWALGRPYDYWGQGTQVTVSSGRYPYDVPDYGSHHHHHH* |
| VHH11 | MKYLLPTAAAGLLLLAAQPAMADVQLVESGGGLVQAGGSLRLSCTTSRSISSIGVMGWYRQAPGKEREFVAFISRNGTFTYYSHSTKGRFTISRDNAKNTVYLQMNSLKPEDTAVYYCNAKFVLREYWGQGTQVTVSSGRYPYDVPDYGSHHHHHH* |
| VHH15 | MKYLLPTAAAGLLLLAAQPAMAQVQLVESGGGSVQAGGSLRLSCAASGSTFSINAIGWYRQAPGKQRELVAAISSGGRANIKYSDSVKGRFTISKDNARKTVNLQMNSLKPEDTAVYYCNARLRTGGKEYWGQGTQVTVSSGRYPYDVPDYGSHHHHHH* |
| VHH18 | MKYLLPTAAAGLLLLAAQPAMADVQLVESGGGLVQDGGSLRLSCTASGSIFSIHGMGWYRQAPGKERELVADIRGRANIKYSDSVKGRFTISKDNARKTVNLQMNSLKPEDTAVYYCNARLRTGGKEYWGQGTQVTVSSGRYPYDVPDYGSHHHHHH* |
| VHH24 | MKYLLPTAAAGLLLLAAQPAMAQVQLVESGGGLVQAGGSLTLSCVASGDTFSKYGVAWFRQASGKEYEFVAAISWSGVNIYYADAVKDRFTVSRDNAKNTGYLQMSSLKPEDTAVYYCAADRLPPYGSTWHFGSWGRGTQVTVSSGRYPYDVPDYGSHHHHHH* |
| VHH02-Fc | MYRMEFGLSWLFLVAILKGVQCQVQLVESGGGLVQAGGSLRLSCAASGRSFSWYTMAWFRQTPGKEREAVAAISWSGDHTYYTDSVKGRFTISRDNAKNTVYLQMNSLKPEDTAVYYCNANGRWALGRPYDYWGQGTQVTVSSEPKSCDKTHTCPPCPAPELLGGPSVFLFPPKPKDTLMISRTPEVTCVVVDVSHEDPEVKFNWYVDGVEVHNAKTKPREEQYNSTYRVVSVLTVLHQDWLNGKEYKCKVSNKALPAPIEKTISKAKGQPREPQVYTLPPSREEMTKNQVSLTCLVKGFYPSDIAVEWESNGQPENNYKTTPPVLDSDGSFFLYSKLTVDKSRWQQGNVFSCSVMHEALHNHYTQKSLSLSPGK* |
| VHH11-Fc | MYRMEFGLSWLFLVAILKGVQCDVQLVESGGGLVQAGGSLRLSCTTSRSISSIGVMGWYRQAPGKEREFVAFISRNGTFTYYSHSTKGRFTISRDNAKNTVYLQMNSLKPEDTAVYYCNAKFVLREYWGQGTQVTVSSEPKSCDKTHTCPPCPAPELLGGPSVFLFPPKPKDTLMISRTPEVTCVVVDVSHEDPEVKFNWYVDGVEVHNAKTKPREEQYNSTYRVVSVLTVLHQDWLNGKEYKCKVSNKALPAPIEKTISKAKGQPREPQVYTLPPSREEMTKNQVSLTCLVKGFYPSDIAVEWESNGQPENNYKTTPPVLDSDGSFFLYSKLTVDKSRWQQGNVFSCSVMHEALHNHYTQKSLSLSPGK* |
| VHH18-Fc | MYRMEFGLSWLFLVAILKGVQCDVQLVESGGGLVQDGGSLRLSCTASGSIFSIHGMGWYRQAPGKERELVADIRGRANIKYSDSVKGRFTISKDNARKTVNLQMNSLKPEDTAVYYCNARLRTGGKEYWGQGTQVTVSSEPKSCDKTHTCPPCPAPELLGGPSVFLFPPKPKDTLMISRTPEVTCVVVDVSHEDPEVKFNWYVDGVEVHNAKTKPREEQYNSTYRVVSVLTVLHQDWLNGKEYKCKVSNKALPAPIEKTISKAKGQPREPQVYTLPPSREEMTKNQVSLTCLVKGFYPSDIAVEWESNGQPENNYKTTPPVLDSDGSFFLYSKLTVDKSRWQQGNVFSCSVMHEALHNHYTQKSLSLSPGK* |
| VHH24-Fc | MYRMEFGLSWLFLVAILKGVQCQVQLVESGGGLVQAGGSLTLSCVASGDTFSKYGVAWFRQASGKEYEFVAAISWSGVNIYYADAVKDRFTVSRDNAKNTGYLQMSSLKPEDTAVYYCAADRLPPYGSTWHFGSWGRGTQVTVSSEPKSCDKTHTCPPCPAPELLGGPSVFLFPPKPKDTLMISRTPEVTCVVVDVSHEDPEVKFNWYVDGVEVHNAKTKPREEQYNSTYRVVSVLTVLHQDWLNGKEYKCKVSNKALPAPIEKTISKAKGQPREPQVYTLPPSREEMTKNQVSLTCLVKGFYPSDIAVEWESNGQPENNYKTTPPVLDSDGSFFLYSKLTVDKSRWQQGNVFSCSVMHEALHNHYTQKSLSLSPGK* |

**Table S2: Cryo-EM data collection, refinement and validation statistics**

| | **legoVHH18–Fab–2C peptide (ternary complex)**<br>EMD-100983<br>PDB 50ZT | **Fab only**<br>EMD-100984<br>PDB 50ZV |
|---|---|---|
| **Data collection and processing** | | |
| Microscope | Glacios (Thermo Fisher Scientific) | Glacios (Thermo Fisher Scientific) |
| Detector | Falcon 4i, Selectris energy filter (Thermo Fisher Scientific) | Falcon 4i, Selectris energy filter (Thermo Fisher Scientific) |
| Magnification | 130,000× | 130,000× |
| Voltage (kV) | 200 | 200 |
| Electron exposure ($e–/Å^2$) | 51.5 | 51.5 |
| Frames per movie | 2,061 EER frames (50 fractions) | 2,061 EER frames (50 fractions) |
| Defocus range (µm) | –0.2 to –2.9 | –0.2 to –2.9 |
| Pixel size (Å) | 0.90 (1.0714) | 0.90 (1.0714) |
| Symmetry imposed | C1 | C1 |
| Micrographs (no.) | 3,805 (of 4,056) | 3,805 (of 4,056) |
| Initial particle images (no.) | 4,395,353 | 4,395,353 |
| Final particle images (no.) | 157,504 | 52,581 |
| Map resolution (Å) | 3.75 | 3.80 |
| FSC threshold | 0.143 | 0.143 |
| Map resolution range (Å) | 3.66–5.34 | 3.80–5.56 |
| **Refinement** | | |
| Initial model used | AlphaFold 3 | AlphaFold 3 |
| Model resolution (Å) | 3.97 | 3.93 |
| FSC threshold | 0.5 | 0.5 |
| Map sharpening B factor ($Å^2$) | –119.4 | –90.1 |
| Model composition | | |
| Non-hydrogen atoms | 4,385 | 3,378 |
| Protein residues | 573 | 442 |
| Ligands | 0 | 0 |
| B factors ($Å^2$), mean | | |
| Protein | 82.1 | 44.3 |
| R.m.s. deviations | | |
| Bond lengths (Å) | 0.011 | 0.005 |
| Bond angles (°) | 1.63 | 0.80 |
| **Validation** | | |
| MolProbity score | 1.81 | 2.03 |
| Clashscore | 3.93 | 10.07 |
| Poor rotamers (%) | 1.85 | 0.26 |
| Ramachandran plot | | |
| Favoured (%) | 93.45 | 91.32 |
| Allowed (%) | 5.49 | 8.68 |
| Disallowed (%) | 1.06 | 0.00 |
| Rama-Z (whole) | 0.17 | –3.25 |
| Model-to-map CC (CC_mask) | 0.75 | 0.81 |
